# Soundscapes as indicators of ecological and environmental differences across spatiotemporal scales: a view from the tropics

**DOI:** 10.64898/2026.11.28.769858

**Authors:** Gaurav Singh, Manjari Jain

**Author notes:** Corresponding author Address for correspondence: Gaurav Singh, Department of Biological Sciences, Indian Institute of Science Education and Research Mohali, Punjab, 140306, India.

## Abstract

Passive acoustic monitoring offers a reliable, scalable, non-invasive way to track ecological and environmental change. However, most ecoacoustic studies have focused on using specific acoustic indices, even though their utility in tracking these changes is much debated. We argue that soundscapes, viewed as emergent traits created by biophony, geophony and anthropophony, are likely to be better proxies as they result from interactions between biological and environmental changes. This study tests whether soundscapes can indicate ecological and environmental variations at the diel, seasonal and habitat scale. We deployed passive acoustic recorders for a full annual cycle in two contrasting ecosystems in India – a tropical dry forest and a peri-urban habitat. 61 acoustic indices were extracted and used as multi-dimensional descriptors of soundscape structure, which were analysed using a combination of unsupervised ordination and clustering and supervised machine-learning methods. We found that soundscapes were strongly differentiated by diel phase, season and habitat type with significant interactive effects between these factors. Classification accuracies exceeded 90% for all tasks, confirming that quantified soundscapes were highly separable by ecological category. Feature importance analysis revealed that different aspects of soundscape structure, such as mid-frequency energy distribution, temporal entropy and the balance of anthropophony to biophony, are informative at different scales. Overall, this study provides a multi-index, ML-based framework for ecoacoustic monitoring and demonstrates that soundscapes are reliable indicators of ecological and environmental changes. When applied contextually, PAM can provide a robust and cost-effective approach for tracking habitat integrity in data-scarce, biodiversity-rich and resource-constrained regions.

**Highlights:**

- Soundscapes serve as reliable ecological indicators across spatio-temporal scale
- Forest and peri-urban soundscapes differ starkly even within a geographic region
- Scale-specific soundscape descriptors identified as indicators of ecological change
- Multi-index, ML-based framework for soundscape indicators in data-scarce tropics
- Standardised PAM protocols for resource-constrained and biodiversity-rich nations

## 1. Introduction

Escalating anthropogenic pressures like climate change, urbanisation and shrinking of natural habitats have put our natural ecosystems and the biodiversity they support at major risks (Newbold et al., 2015). Documenting existing biodiversity and monitoring its fluctuations are primary concerns of mitigation strategies, serving as the foundation for formulating effective conservation and management plans (Lahoz-Monfort and Magrath, 2021). But tracking such changes is not an easy task as traditional methods, often reliant on extensive fieldwork, are not only costly, time and energy intensive but also struggle with logistical challenges of regularly accessing remote or rugged terrains. As changes within ecosystems are often mirrored in acoustic activity patterns, sound offers a promising alternative here. Measuring shifts in the acoustic environment can show underlying ecological and environmental changes, thus offering valuable insights into ecosystems state. Adopting this notion, Passive Acoustic Monitoring (PAM) has surfaced as a powerful, non-invasive tool for tracking patterns of biodiversity and environmental change (Sugai et al., 2019). Over time, advancements in compact and low cost digital audio equipment have made it easier to use PAM for collection of ecoacoustic data at broad spatiotemporal scales (Hill et al., 2019; Stowell and Sueur, 2020). But this increased accessibility has also resulted in an overwhelming influx of data, making effective data management and analysis harder and demands a massive investment of resources, be it human experts or machine learning algorithms, especially if the focus is on isolating individual signals (Ghani et al., 2023; Kułaga and Budka, 2019; Sethi et al., 2020).

To address this, ecoacoustic research has shifted its focus from analysing individual signals to whole soundscapes (Sueur and Farina, 2015). A soundscape is the composite acoustic environment (**Figure 1**), integrating biological sounds produced by animals (biophony), non-biological natural sounds like wind, rain, or flowing water (geophony) and anthropogenic sounds, including speech, traffic noise and machinery (anthropophony) (Pijanowski et al., 2011; Sethi et al., 2020). Ecological variables like species composition, abundance, community structure and activity patterns all leave unique traces in the biological soundscapes that vary predictably over diel cycles, seasons and habitats (Farina and Gage, 2017; Pijanowski et al., 2011). Thus, the species that inhabit a habitat and their activities are actually the source of biophony. Geophony is driven by environmental variables like wind, precipitation, hydrology and habitat structure, which vary with climate, topography and vegetation (Farina and Gage, 2017; Pijanowski et al., 2011). Anthropophony shows the intensity of human activity from chronic traffic and industrial noise to sporadic activities (Pijanowski et al., 2011). When taken as a whole, these components indicate that a soundscape is an emergent ecological trait driven by the interaction of biotic, abiotic and anthropogenic processes rather than random acoustic noise. This implies that variation in soundscapes across space and time is in fact inherently informative. As diel phase changes from day to night, the composition and activity of faunal assemblages is going to change, thus changing the nature of the biophony. Similarly, diurnal and nocturnal geophysical processes and human activities will further modify the acoustic pattern (Bradfer-Lawrence et al., 2020; Bradfer-Lawrence et al., 2019). Changes in seasons affect species phenology, vegetation structure, resource availability, weather conditions and all these factors influence both the biophony and geophony of the area. Differences in habitat composition, structure and disturbances also lead to different soundscapes (Sethi et al., 2020; Slabbekoorn, 2004). Therefore, if underlying ecological end environmental variables vary, it is expected to see differences in soundscapes’ components across diel, seasonal and spatial scales. In practice, however, it is quite difficult to separate biophony, geophony and anthropophony, especially in species-rich tropical systems where signals overlap in time and frequency (Alcocer et al., 2022; Bradfer-Lawrence et al., 2019). Moreover, it makes more sense to take the entire soundscape under the lens so as to justify its emergent nature, as considering individual components might discard ecologically relevant information from others. These observations encourages a conceptual change that asks whether soundscapes as a whole can function as ecological and environmental indicators across spatiotemporal scales rather than looking at individual sounds/taxa or components to measure the ecological state.

**Figure 1:**
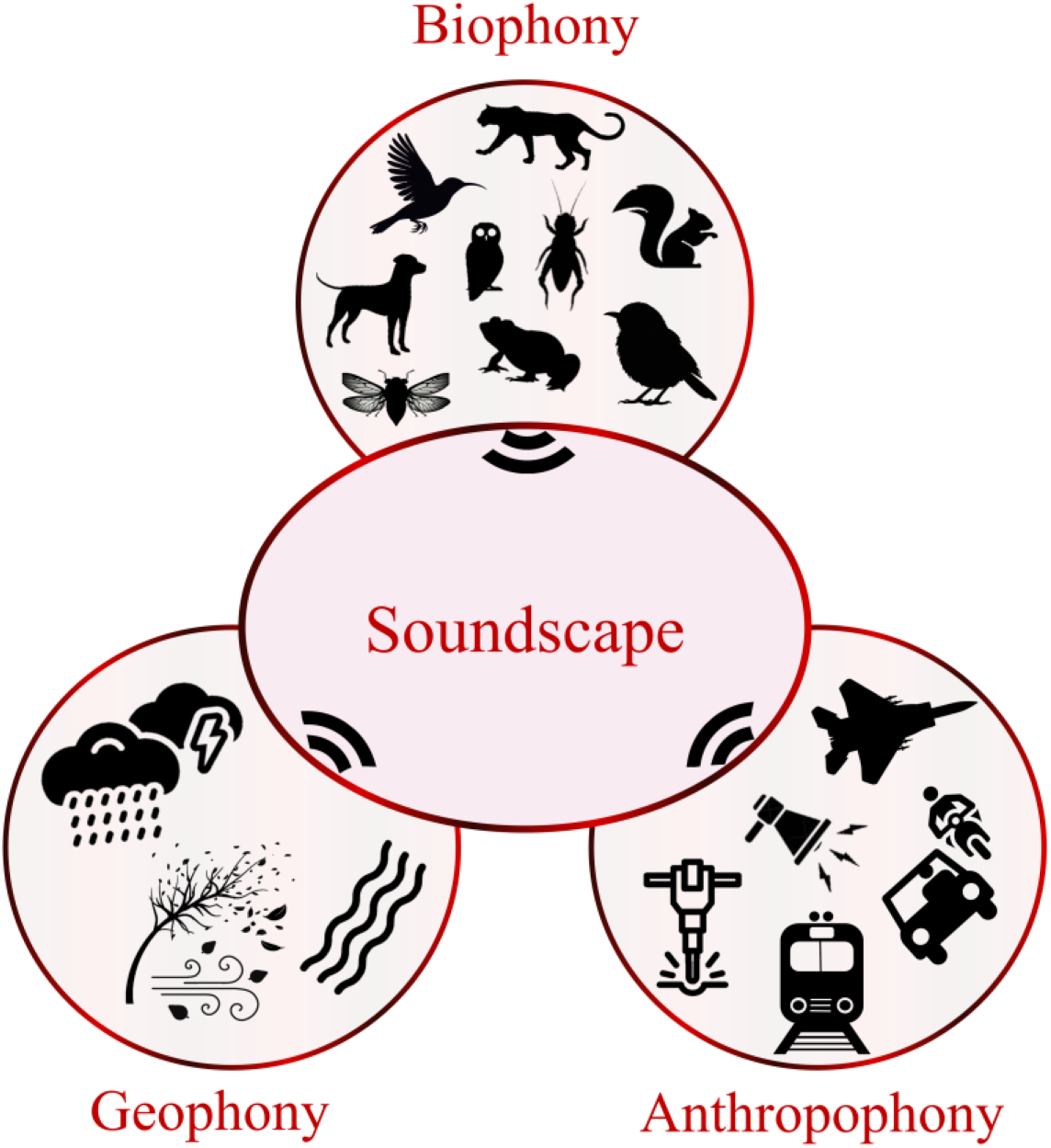
Components of a Soundscape. Illustration of the three primary elements of a soundscape: biophony (biological sounds), geophony (natural abiotic sounds) and anthropophony (human-made sounds).

The complexity of soundscapes, coupled with the need to extract meaningful information from the large volumes of passively collected acoustic data, led to the development of acoustic indices. These indices are mathematical tools designed to quantify the distribution of sound energy across frequency and time in sound recordings (Sueur et al., 2014). Acoustic indices can serve as indicators of biodiversity (Gibb et al., 2019) and studies on biodiversity estimation have correlated specific indices with species richness and diversity (Bradfer-Lawrence et al., 2020; Dröge et al., 2021; Eldridge et al., 2018). However, results vary across biomes (Alcocer et al., 2022), with even similar indices yielding inconsistent outcomes in different ecosystems (Allen-Ankins et al., 2023; Bicudo et al., 2023; Fuller et al., 2015; Machado et al., 2017; Mammides et al., 2017; Sethi et al., 2023). Such variability is unsurprising if acoustic indices are treated as indicators in themselves (Sugai et al., 2026), as no single summary statistic can fully represent a soundscape that simultaneously encodes signatures of variation in the biotic environment, abiotic conditions and anthropogenic disturbances. Therefore, building up on our initial framing, we treat the soundscape itself as the ecological and environmental indicator and use the acoustic indices as measurement tools only. We don’t consider acoustic indices as the end-points in this framework but as the descriptors of the soundscape structure which can then be mapped back to ecological and environmental variables. Understanding soundscapes as a whole requires identifying factors which shape them and examining whether these factors affect soundscapes independently or interactively. Acoustic indices can be used to analyse soundscape patterns and dynamics (Bradfer-Lawrence et al., 2024), but they must be considered collectively if they are to capture the multi-dimensional nature of soundscape variation.

Despite considerable growth in ecoacoustic research, important habitat-level gaps remain. PAM has been used to study a variety of habitats, with a predominant focus on temperate regions (Allen-Ankins et al., 2023; Scarpelli et al., 2023) and tropical rainforests (Bradfer-Lawrence et al., 2020; Sethi et al., 2023). Soundscapes of Tropical Dry Forests (TDFs) on the other hand, have not received as much attention. TDFs, marked by long periods of little to no precipitation and clear shifts in seasons, are vital ecosystems but are under major risks due to global environmental changes. Conservation efforts have also predominantly targeted humid tropical forests, leaving dry forests largely overlooked (Siyum, 2020), with some exceptions but who have correlated biodiversity with a handful of acoustic indices (Kotian et al., 2024; Retamosa Izaguirre and Ramírez-Alán, 2018). TDFs located within the monsoon-influenced subtropical climate category (*Cwa*) (Köppen, 1884), a biome sharing features with both temperate and tropical ecosystems are even less represented and only a few studies have examined the soundscapes of such biomes (Turlington et al., 2024). At the same time, in many tropical regions, biodiversity continues to thrive in urban/peri-urban ecosystems, and with increasing urbanisation, it becomes increasingly important to study such soundscapes to capture shifts in habitat integrity driven by anthropogenic pressures. However, urban ecosystems have received even less attention in soundscape studies (Turlington et al., 2024). More recently, ecoacoustic studies have started to emerge with specific focus on human-altered environments such as farms and pastures (Barbaro et al., 2022; Ng et al., 2018) and a few focussing exclusively on fully urbanised areas (Quinn et al., 2023; Sangermano, 2022), but tropical per-urban habitats are still sparsely studied in this context.

Beyond these habitat gaps, methodological limitations constrain the broader use of soundscapes as indicators. To date, over 60 acoustic indices have been proposed to quantify different aspects of soundscapes (Buxton et al., 2018b), but no single index provides a holistic assessment of environmental variations. Recent research recommends utilising a combination of indices (Allen-Ankins et al., 2023; Eldridge et al., 2018), integrated with computational techniques, including machine learning algorithms, to enhance analytical robustness (Bradfer-Lawrence et al., 2019; Gómez et al., 2018; Mammides et al., 2025; Sethi et al., 2023). Still, many applications rely on a small set of conventional indices and risks under-representing the multi-dimensional nature of soundscapes, thus contributing to inconsistent results across systems (Alcocer et al., 2022; Turlington et al., 2024).

Motivated by these ecological and methodological gaps, this study focuses on assessing the efficacy of using soundscapes as proxies for ecological and environmental variation across different temporal and spatial scales. Towards this, the study was carried out in two contrasting but geographically proximate ecosystems - a TDF and a peri-urban habitat with elevated anthropogenic activities. We treat soundscapes as complex, multi-dimensional indicators and use an extensive suite of 61 acoustic indices in combination with unsupervised ordination and supervised classification techniques to quantify soundscape structure. Specifically, we ask - i) Do soundscapes vary predictably across diel and seasonal scales in ways that reflect underlying ecological and environmental changes? ii) Do soundscapes differ between an undisturbed TDF and a peri-urban habitat having significant anthropogenic activities, and can these differences serve as indicators of habitat integrity? iii) Do diel, seasonal and habitat-specific factors influence soundscape in an independent or interactive manner, and what does this imply for the design and interpretation of soundscape-based indicator monitoring?

By addressing these questions in an understudied TDF and a peri-urban habitat, this study aims to advance the use of soundscapes as ecological and environmental indicators and to provide a multi-index, multi-scale framework for long term ecological monitoring in overlooked, data-scarce and rapidly changing ecosystems.

## 2. Methodology

A breakdown of the research methodology used in this study can be seen in **Figure S1**. Details for each step are given in the following subsections.

### 2.1 Study area

This study was carried out in two locations, namely, Indian Institute of Science Education and Research Mohali (IISER; 30°39’54.7"N 76°43’46.6"E) and Siswan Reserve Forest (Siswan; 30°52’05.2"N 76°44’45.5"E), both located in the foothills of the Shivalik mountain range (∼300 m asl) in Mohali district of Punjab state in Northwestern India. The two locations are ecologically distinct with IISER representing a peri-urban habitat and Siswan, approximately 30 km away from IISER, representing a natural landscape devoid of human activity (**Figure 2**). The habitat on IISER campus (∼125 acres), is a mix of open grasslands, planted woodlands and residential buildings with high human footfall and proximity to roads, while Siswan (∼3200 acres), part of the larger Shivalik Forest belt, offers a more natural forest environment characterised by a tropical dry deciduous vegetation (Singh and Chaturvedi, 2017). Both habitats fall under the *Cwa* category as per Köppen climate classification (Köppen, 1884) and experience a monsoon-influenced humid subtropical climate, with temperatures ranging from cool winters to hot summers and significant monsoonal rainfall during certain months. Extended vegetation lists and landscape details are provided in the Supplementary Information.

**Figure 2:**
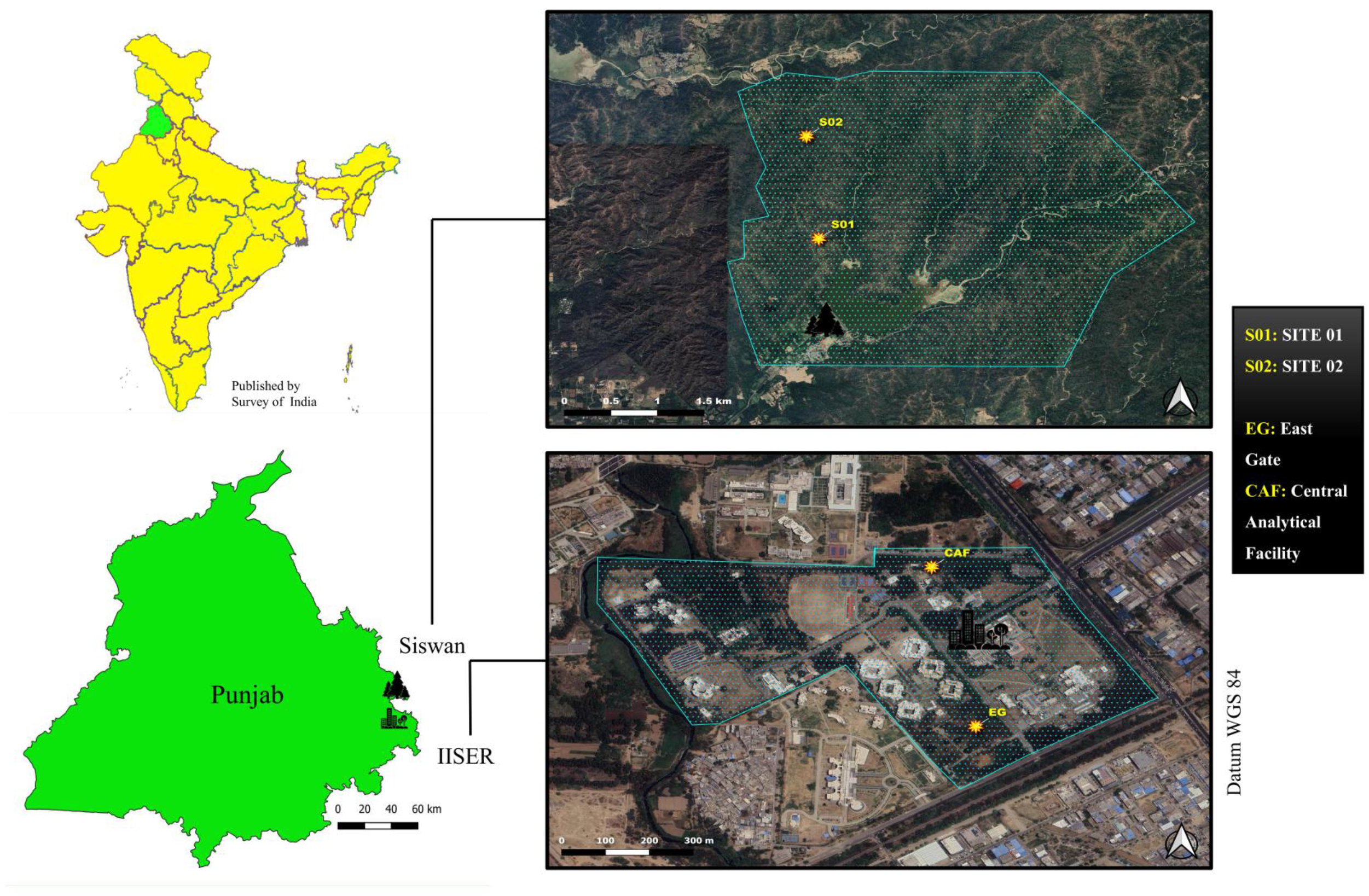
Map Showing Spatial Distribution of Study Sites in Punjab, India. The figure illustrates the geographical context of the study, highlighting the two habitats in Punjab, India, used for audio recording deployments: Siswan Reserve Forest (top) and IISER Mohali campus (bottom). Key sites within each habitat are marked with yellow stars: S01 (SITE 01) and S02 (SITE 02) in Siswan, and EG (East Gate) and CAF (Central Analytical Facility) at IISER. Blue polygons represent the estimated habitat boundaries. The maps are overlaid on satellite imagery (Datum WGS 84) for spatial reference.

### 2.2 Recording Protocol

Soundscape data were collected using AudioMoth v1.2x devices (Hill et al., 2019), selected for their portability and cost-effectiveness. Recorders were configured with a 48 kHz sampling rate (frequency response: 0-24 kHz), 16-bit depth resolution and medium gain (30.6 dB) (Hill et al., 2019). To account for spatial variability, two sites were selected in each habitat and one recorder was deployed per site (**Figure 2**). Recorders were mounted on trees at a height of 1.5-2 m and programmed to operate continuously for 24 hours, using a duty cycle of 10 minutes of recording followed by a 5-minute pause. Data collection spanned November 2022-October 2023, with each site recorded for at least 7 consecutive days per month. This extensive temporal coverage enabled detailed analysis of both seasonal and diel acoustic patterns, as well as spatial differences between habitats. In total, 31,008 audio files, representing 5,168 hours of data, were used for analysis. Detailed deployment information and site-specific notes are provided in the Supplementary Information.

### 2.3 Extraction of Acoustic Indices

A high-performance computing cluster PARAM Smriti was utilised to extract 61 distinct acoustic indices from each 10-minute recording. We employed an efficient open-source Python package, *scikit-maad* v1.3 (Ulloa et al., 2021), to calculate these indices, which summarise the acoustic energy distribution across temporal (16 indices), spectral (44 indices) and spectro-temporal (1 index) dimensions (**Table S1**). The motivation for employing a multi-feature approach with 61 acoustic indices was to comprehensively capture the complexity, diversity and dynamics of soundscapes from multiple dimensions (Sueur et al., 2014). To reduce the influence of short-term variations and focus on more stable, long-term trends, a hierarchical averaging strategy (see Supplementary) was applied across spatial and temporal scales.

### 2.4 Data Visualisation & Analyses

#### 2.4.1 t-SNE & K-means Clustering

All analyses were performed in R v4.2.3 (R Core Team, 2023). To visualise high-dimensional data with 61 features on a 2-dimensional manifold, we applied t-distributed stochastic neighbour embedding (t-SNE), an unsupervised non-linear dimensionality reduction technique known for preserving local data structure (Van Der Maaten and Hinton, 2008). We used the Barnes-Hut implementation of t-SNE through the *Rtsne* package (Krijthe, 2015) to visualise potential clustering of soundscapes across habitats, seasons and diel phases. Following dimensionality reduction, K-means clustering assigned each data point to a cluster - two clusters for diel variation (Day/Night), four for seasonal variation (Post-Monsoon/Winter/Summer/Monsoon) and two for spatial variation (Urban/Forest). Clustering was performed using the *kmeans()* function (R Core Team, 2023). To assess clustering performance, we generated confusion matrices comparing the cluster assignments to known classes and calculated balanced accuracy, which accounts for class imbalance. Technical details on parameter tuning and validation measures are mentioned in the Supplementary.

#### 2.4.2 NMDS & PERMANOVA

To complement the visual insights provided by t-SNE and K-means clustering, we performed Non-Metric Multidimensional Scaling (NMDS) with Permutational Analysis of Variance (PERMANOVA) as a more robust multivariate statistical framework. NMDS provided a broader global perspective compared to the local cluster-focused approach of t-SNE. The *metaMDS()* function was used to project the data into a 2-dimensional ordination space. *Stress* values, representing the goodness-of-fit for the NMDS model, were monitored, with values below 0.2 considered acceptable (Kruskal, 1964). To validate the patterns observed in NMDS and ensure they were not just artifacts of data visualisation, PERMANOVA was applied to NMDS scores. It allowed us to statistically evaluate the effect of diel phase, season, habitat and their interactions, on soundscape variation (Bradfer-Lawrence et al., 2019; Do Nascimento et al., 2020). See Supplementary for full details. All analyses were carried out in R v4.2.3 (R Core Team, 2023).

#### 2.4.3 Supervised Classification of Soundscapes and Feature Importance

Building on the unsupervised analyses, we adopted a supervised classification method using Support Vector Machines (SVM) to test how well quantified soundscapes could be classified across habitats, diel phases and seasons. The fundamental difference involves direct training on labelled data to maximise predictive accuracy on unseen data rather than exploring latent structure or dissimilarity in the data. Acoustic indices served as feature representations of the soundscape. This allowed us to evaluate the separability of soundscapes in the feature space and to identify which aspects of the soundscapes contributed most to this separability. The analysis was conducted in Python 3.8, using Jupyter Notebook (Toomey, 2017) and an SVM learner was created using the *SVC()* function from the *sklearn* library (Pedregosa et al., 2011). Classification performance was evaluated using standard metrics including accuracy, balanced accuracy, precision, recall, F1-score and ROC-AUC. To address potential redundancy among indices, correlation filtering was also done. Furthermore, to determine which acoustic indices had the greatest impact on classification performance, we performed a Permutation Importance analysis. The implementation protocol, hyperparameter tuning, model evaluation metrics details, correlation analysis and feature importance analysis are described in the Supplementary Information.

## 3. Results

### 3.1 t-SNE & K-means Clustering

**Table 1** provides the balanced accuracy scores for each clustering scenario, which in conjunction with the figures allow us to infer patterns of variation in soundscapes. **Figures 3-5** illustrate the t-SNE embeddings of the averaged acoustic indices for each class (diel phase, season, or habitat).

**Figure 3:**
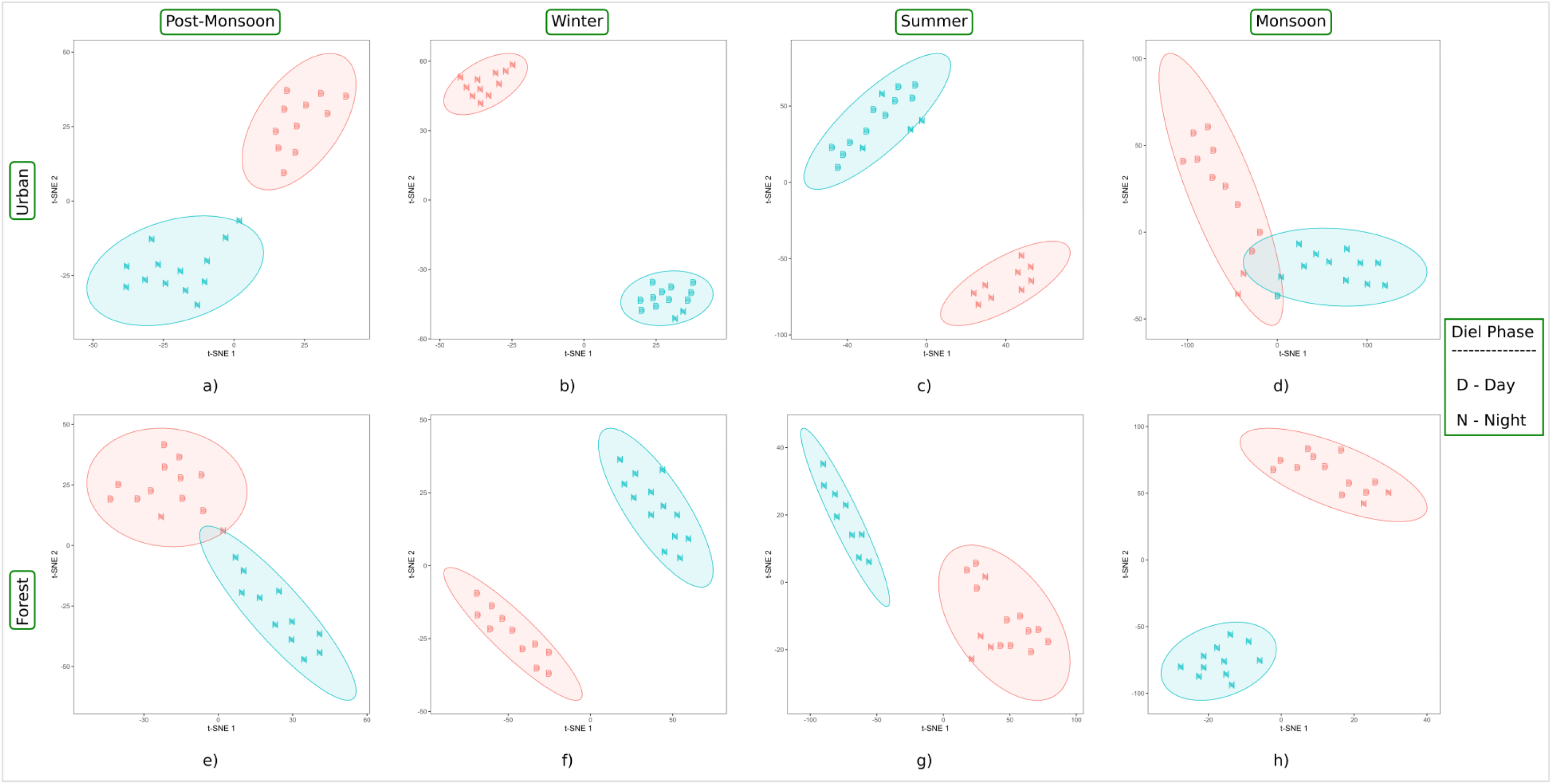
t-SNE & K-means Clustering: Diel Variation in Soundscapes. This figure presents t-SNE projections with K-means clustering, illustrating the grouping patterns of diurnal and nocturnal soundscapes across four seasons (columns) and two habitats (rows). Panels a)-d) depict the Urban habitat, while panels e)-h) represent the Forest habitat. Each point corresponds to the t-SNE embedding of averaged acoustic indices for either Day (D) or Night (N) hours, with ellipses representing 95% confidence intervals for each cluster. Axes represent the t-SNE 1 and t-SNE 2 components.

**Table 1:** Summary of clustering performance, including optimal perplexity values, silhouette scores and balanced accuracy, for the t-SNE and K-means clustering analyses conducted to examine diel, seasonal and spatial variations in soundscapes. Metrics are presented for each analysis scenario, covering combined Day-Night data, as well as separate analyses for Day and Night phases, across Urban and Forest habitats in different seasons.

| ***Figure ID*** | ***Optimal Perplexity*** | ***Silhouette Score*** | ***Balanced Accuracy (%)*** |
|---|---|---|---|
| *Figure 3 – a) Urban::Post-Monsoon* | 7 | 0.7227 | 100 |
| *Figure 3 – b) Urban::Winter* | 7 | 0.9101 | 92.31 |
| *Figure 3 – c) Urban::Summer* | 6 | 0.7976 | 84.61 |
| *Figure 3 – d) Urban::Monsoon* | 6 | 0.5742 | 87.76 |
| *Figure 3 – e) Forest::Post-Monsoon* | 6 | 0.6558 | 92.31 |
| *Figure 3 – f) Forest::Winter* | 7 | 0.7732 | 100 |
| *Figure 3 – g) Forest::Summer* | 5 | 0.7953 | 84.61 |
| *Figure 3 – h) Forest::Monsoon* | 6 | 0.8648 | 92.31 |
| *Figure 4 – a) Urban::Day-Night* | 10 | 0.5696 | 77.08 |
| *Figure 4 – b) Urban::Day* | 5 | 0.8123 | 100 |
| *Figure 4 – c) Urban::Night* | 5 | 0.7184 | 88.46 |
| *Figure 4 – d) Forest::Day-Night* | 11 | 0.6821 | 54.17 |
| *Figure 4 – e) Forest::Day* | 6 | 0.7409 | 90.90 |
| *Figure 4 – f) Forest::Night* | 7 | 0.7305 | 69.23 |
| *Figure 5 – a) Day-Night::Post-Monsoon* | 7 | 0.6535 | 100 |
| *Figure 5 – b) Day-Night::Winter* | 6 | 0.5654 | 100 |
| *Figure 5 – c) Day-Night::Summer* | 9 | 0.6829 | 50 |
| *Figure 5 – d) Day-Night::Monsoon* | 14 | 0.6054 | 72.91 |
| *Figure 5 – e) Day::Post-Monsoon* | 5 | 0.9359 | 100 |
| *Figure 5 – f) Day::Winter* | 5 | 0.8936 | 100 |
| *Figure 5 – g) Day::Summer* | 5 | 0.7714 | 100 |
| *Figure 5 – h) Day::Monsoon* | 5 | 0.7017 | 100 |
| *Figure 5 – i) Night::Post-Monsoon* | 6 | 0.6140 | 100 |
| *Figure 5 – j) Night::Winter* | 6 | 0.9578 | 100 |
| *Figure 5 – k) Night::Summer* | 8 | 0.5285 | 61.54 |
| *Figure 5 – l) Night::Monsoon* | 5 | 0.7476 | 92.31 |

#### 3.1.1 Diel Variation

Applying K-means clustering to t-SNE projections revealed clear separation between diurnal and nocturnal soundscapes across all four seasons and both habitats (**Figure 3**). Although clear clusters for Day and Night phases are visible, the degree of separation varies depending on the season and habitat. The quality of clustering was evaluated using silhouette scores (**Table 1**). Silhouette scores above 0.5 are generally considered acceptable, with values approaching 1 indicating better-defined clusters (Ullah et al., 2022). **Table 1** shows that most silhouette scores exceeded 0.7, demonstrating strong clustering in general. However, two exceptions exhibited lower scores: Urban::Monsoon (0.5742) and Forest::Post-Monsoon (0.6558). These lower values correspond to overlapping clusters, as shown in **Figures 3 d)** & **e)**, indicating that clustering in these cases was less well-defined. The balanced accuracy scores calculated from the confusion matrices consistently exceeded 80% across all cases. The lowest accuracy (84.61%) was observed during the Summer season for both habitats. For the Post-Monsoon and Winter seasons, accuracy values exceeded 90%, with some reaching even 100%, particularly in Urban::Post-Monsoon and Forest::Winter (**Table 1**).

#### 3.1.2 Seasonal Variation

The clustering results for seasonal variation in soundscapes across habitats are shown in **Figure 4**. Initially, K-means clustering was applied to the combined 24-hour data points for both habitats, with the number of clusters set to four, corresponding to the four predefined seasons. However, despite selecting optimal perplexity values, the resulting silhouette scores were relatively low (0.5696 for Urban and 0.6821 for Forest, see **Table 1**), indicating poorly defined clusters for the combined Day-Night data. This limitation is evident in the t-SNE plots (**Figure 4 a** & **d**), where potential subclusters within clusters suggest complex interactions between diel phases and seasonal soundscapes. Specifically, it appears that diel effects might be interacting with seasonal variation in ways that blur the boundaries between seasons, potentially resulting in Day time soundscape of a season being more similar to Night time soundscape of another, resulting in relatively low balanced accuracy scores (77.08% for Urban and 54.17% for Forest, **Table 1**). We, therefore, performed K-means clustering for Day only and Night only data. As expected, clustering performance improved significantly in both habitats, validating the potential interactive effects between seasonal and diel variation. For the Urban habitat, Day data (**Figure 4 b**) achieved the highest silhouette score (0.8123) and a balanced accuracy of 100% (**Table 1**). Night data (**Figure 4 c**) also produced acceptable results, with a silhouette score of 0.7184 and a balanced accuracy of 88.46% (**Table 1**), though some overlap was observed between Winter and Summer seasons. In the Forest habitat, clustering of Day data (**Figure 4 e**) showed improvement, achieving a silhouette score of 0.7409 and a balanced accuracy of 90.90% (**Table 1**). Although some overlap between Monsoon and Post-Monsoon clusters was observed, the overall clustering was robust. However, for Night data in Forest habitat (**Figure 4 f**), clustering was less distinct. With a silhouette score of 0.7305 and a balanced accuracy of 69.23% (**Table 1**), Post-Monsoon and Summer Night soundscapes were largely indistinguishable, effectively forming three clusters instead of four. This indicates that seasonal variation in the Forest habitat at Night is less pronounced, leading to reduced clustering accuracy.

**Figure 4:**
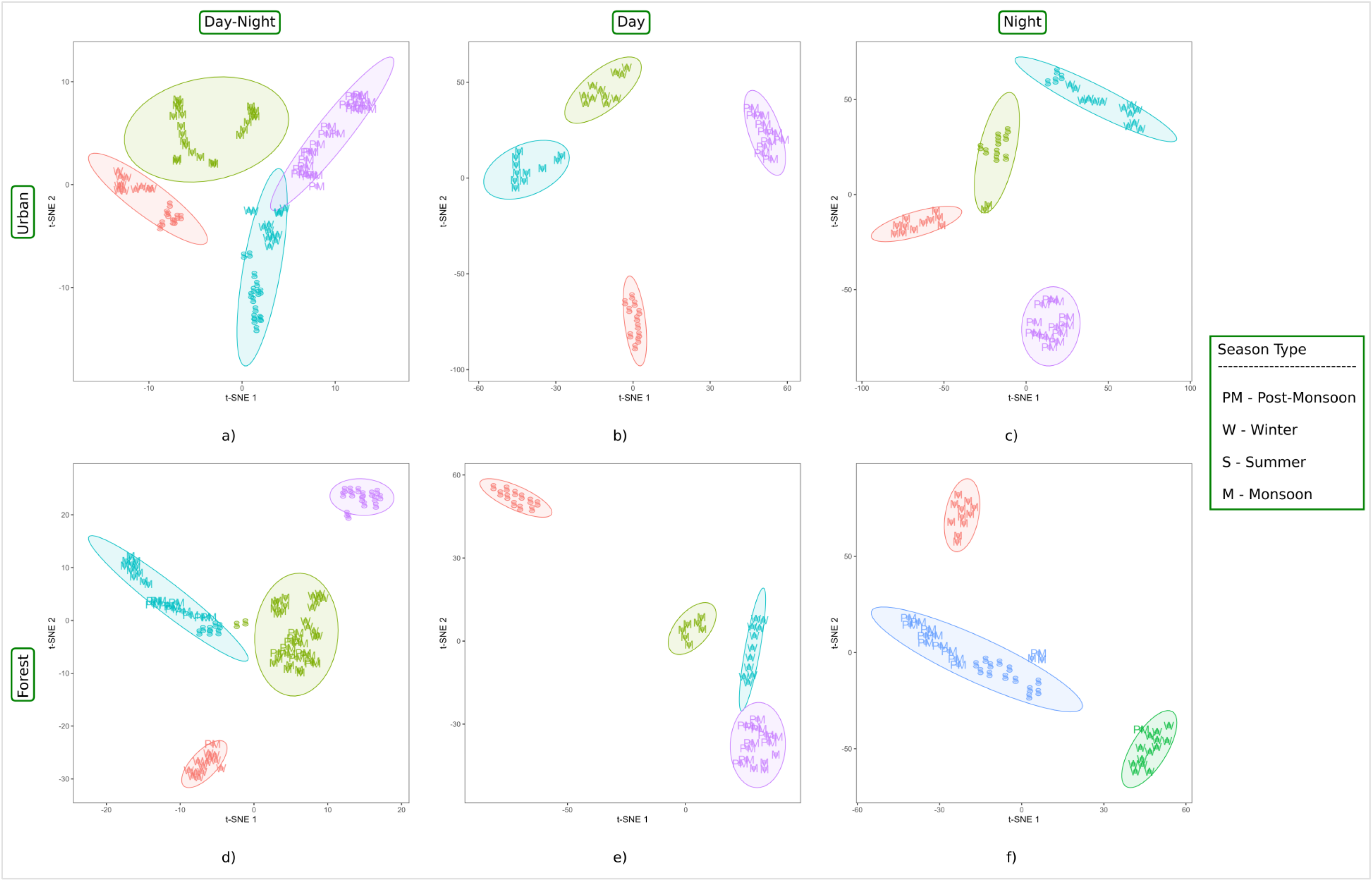
t-SNE & K-means Clustering: Seasonal Variation in Soundscapes. This figure displays t-SNE projections with K-means clustering, illustrating the grouping patterns of seasonal soundscapes across diel phases and habitats. Panels a)-c) correspond to the Urban habitat, while panels d)-f) represent the Forest habitat. Each point reflects the t-SNE embedding of averaged acoustic indices for each season: Post-Monsoon (PM), Winter (W), Summer (S), and Monsoon (M). Ellipses denote 95% confidence intervals for each cluster and the axes represent the t-SNE 1 and t-SNE 2 components.

#### 3.1.3 Spatial Variation

This analysis assessed separation between Urban and Forest soundscapes across seasons (**Figure 5**). As in the *Seasonal Variation* analysis, clustering was also performed separately for Day and Night phases. For the combined Day-Night clustering, silhouette scores across seasons indicated moderate cluster separability (**Table 1**). Nevertheless, balanced accuracy reached 100% for both the Post-Monsoon and Winter seasons. However, accuracy dropped significantly during the Monsoon (72.91%) and Summer (50%) seasons (**Table 1**), where soundscapes from the two habitats showed greater overlap, resulting in weaker clustering (**Figure 5 c** & **d**). Day-only clustering produced well-defined clusters (**Figures 5 e-h**), with silhouette scores consistently exceeding 0.7 (**Table 1**). Balanced accuracy values for all seasons during the daytime were 100% (**Table 1**), indicating clear acoustic separability between Urban and Forest soundscapes. Night-only clustering, on the other hand, showed greater variability. During the Post-Monsoon, Winter and Monsoon seasons (**Figure 5 i, j & l**), clustering was satisfactory, with silhouette scores ranging from 0.6140 to 0.9578 and balanced accuracy values near or at 100% (**Table 1**). However, the Summer season during the night (**Figure 5 k**) showed poor clustering performance, with a silhouette score of 0.5285 and a balanced accuracy of 61.54% (**Table 1**). This may suggest that the acoustic characteristics of Urban and Forest soundscapes become more similar during Summer nights, leading to reduced clustering accuracy. In summary, the results for spatial variation indicate that, while Urban and Forest soundscapes are generally distinguishable across seasons, diel phase plays a critical role in their acoustic separation. Daytime recordings yielded better clustering than nighttime recordings and while some seasons, such as Summer, presented challenges in distinguishing between habitats, others like Post-Monsoon and Winter showed strong acoustic separability.

**Figure 5:**
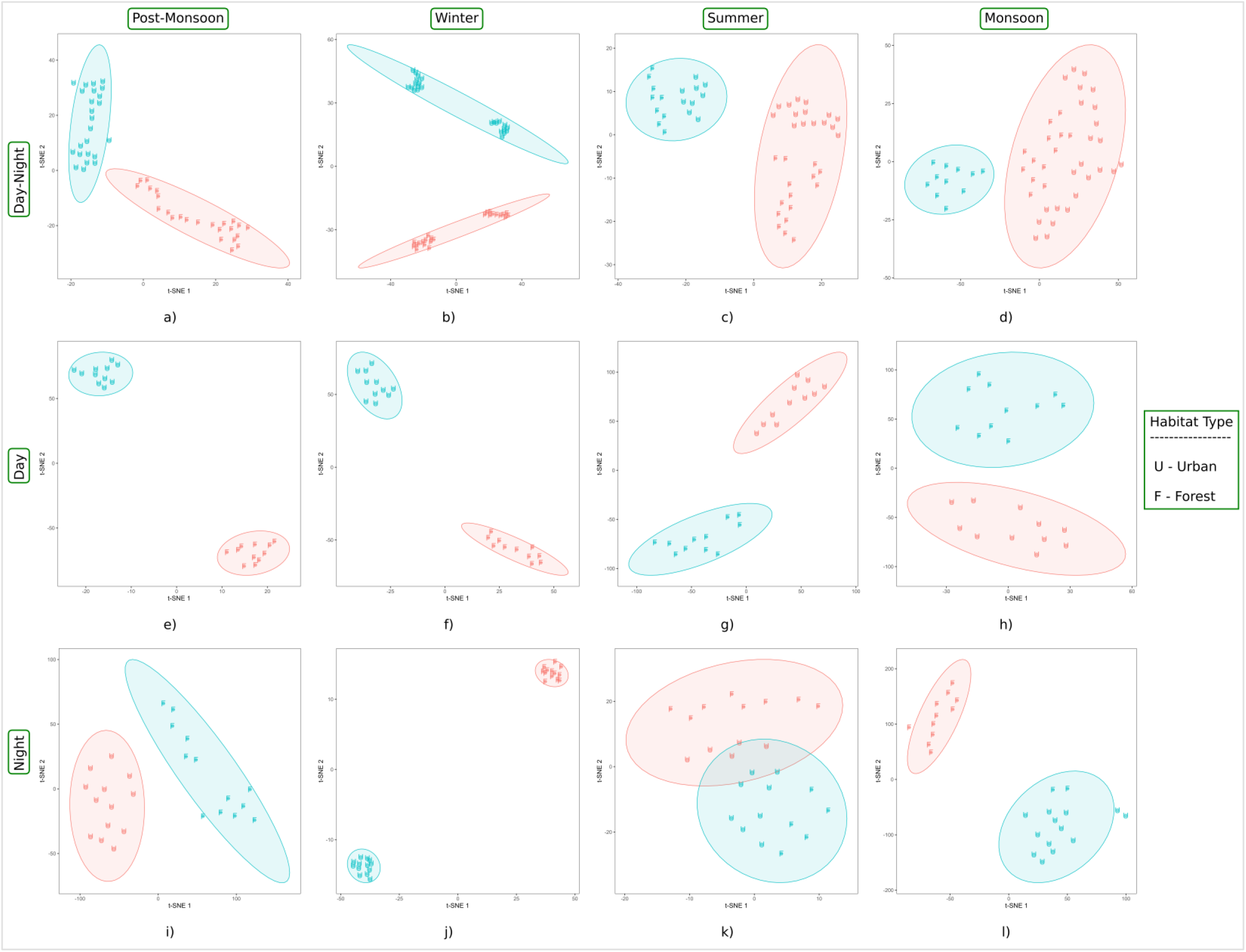
t-SNE & K-means Clustering: Spatial Variation in Soundscapes. This figure depicts t-SNE projections with K-means clustering, illustrating spatial variation between Urban (U) and Forest (F) soundscapes across seasons and diel phases. Panels a)-d) present clustering results for combined Day-Night data, panels e)-h) display clustering for Day time data, and panels i)-l) show clustering for Night time data. Each point represents the t-SNE embedding of averaged acoustic indices, with ellipses denoting 95% confidence intervals for each cluster. The axes correspond to the t-SNE 1 and t-SNE 2 components.

### 3.2 NMDS & PERMANOVA

NMDS ordination (**Figure 6**) revealed a clear separation between Day and Night Soundscapes along the NMDS 2 axis, with seasonal variation also evident through relatively distinct groupings across both NMDS axes. However, habitat differentiation was less evident in the ordination space. Nevertheless, clearer separations emerged when considering interaction effects, such as the interplay between habitat and season. The stress value of 0.12 (**Figure 6**) indicates reliable and interpretable ordination (Tyler and Kowalewski, 2014). The PERMANOVA results (**Table 2**) provided statistical confirmation of these patterns, indicating that Diel Phase, Season, Habitat and their two-way and three-way interactions all significantly contributed to soundscape variation (all p < 0.01). Season explained the largest proportion of variation (R² = 0.25), followed by Diel Phase (R² = 0.12), Habitat (R² = 0.07) and the interaction terms (R² ranging from 0.01 to 0.08) (**Table 2**). However, Pseudo-F values indicate that Diel Phase (F = 86.5454), followed by Season (F = 59.9596) exerted the strongest influence on soundscape dissimilarity, while Habitat contributed the least to this pattern, consistent with the trends observed in the NMDS plot.

**Figure 6:**
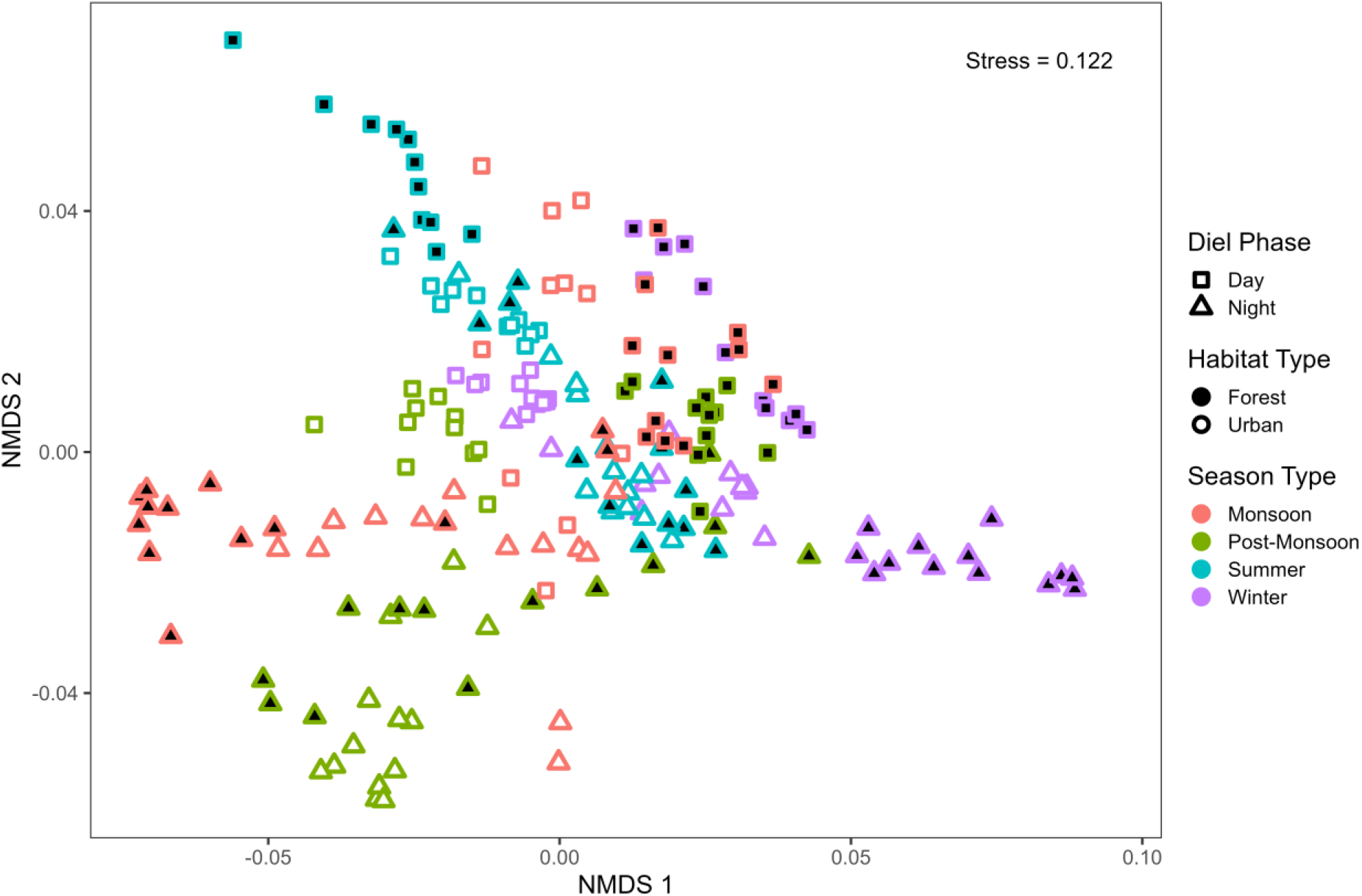
NMDS Ordination of Soundscape Variation Across Seasons, Habitats and Diel Phases. This figure shows NMDS ordination based on Bray-Curtis dissimilarity, highlighting soundscape variation across seasons, habitats and diel phases. The stress value of 0.122 indicates a reliable two-dimensional representation of the data. Each point represents a soundscape sample (mean acoustic indices), with colours distinguishing seasons and shapes indicating diel phases (squares for Day, triangles for Night). Habitat types are differentiated by shape fill: empty shapes represent Urban soundscapes, while filled shapes denote Forest soundscapes.

**Table 2:** PERMANOVA results for testing the effects of Diel Phase, Season and Habitat on soundscape variation, including their interaction terms. The table provides degrees of freedom (Df), sums of squares (SumOfSqs), proportion of explained variance (R2), pseudo-F statistics (F) and associated p-values with significant results highlighted in bold.

| ***Predictor*** | ***Df*** | ***SumOfSqs*** | ***R<sup>2</sup>*** | ***F*** | ***p-value*** |
|---|---|---|---|---|---|
| *Diel Phase* | 1 | 0.0173 | 0.1217 | 86.5454 | **0.001** |
| *Season* | 3 | 0.036 | 0.253 | 59.9596 | **0.001** |
| *Habitat* | 1 | 0.0105 | 0.074 | 52.6264 | **0.001** |
| *Diel Phase:Season* | 3 | 0.0239 | 0.168 | 39.8088 | **0.001** |
| *Diel Phase:Habitat* | 1 | 0.0017 | 0.0121 | 8.5721 | **0.001** |
| *Season:Habitat* | 3 | 0.0123 | 0.0866 | 20.5175 | **0.001** |
| *Diel Phase:Season:Habitat* | 3 | 0.0053 | 0.037 | 8.7618 | **0.001** |
| *Residual* | 176 | 0.0353 | 0.2476 |  |  |
| *Total* | 191 | 0.1424 | 1 |  |  |

### 3.3 Supervised Classification of Soundscapes and Feature Importance

#### 3.3.1 Model Evaluation

- **Diel Phase:** The confusion matrix for Diel Phase classification (**Figure 7 d**) shows balanced performance across Day and Night classes. The classifier achieved an accuracy of 93.75% and a balanced accuracy of 93.79% (**Table 3**), indicating that both classes were predicted with similar reliability. Precision, recall and F1-scores were consistently high (approximately 0.94 for each metric) (**Table 3**), showing the model’s effectiveness in accurately identifying both classes with minimal false positives or false negatives. Additionally, the ROC-AUC (**Figure 7 g**) confirmed the classifier’s strong performance, with an AUC of 0.98..
- **Habitat Type:** For Habitat classification, confusion matrix (**Figure 7 e**) showed minimal misclassifications. The model achieved a balanced accuracy of 96.88%, which matched the overall accuracy (**Table 3**) due to the equal distribution of samples between Urban and Forest classes. Precision, recall and F1-scores were all above 0.97 (**Table 3**), indicating the model’s strong capability to both detect and accurately classify each habitat type. The ROC-AUC score of 0.99 (**Figure 7 h**) further confirmed good classification performance.
- **Season Type:** Season classification was relatively the most challenging of the three tasks (**Figure 7 f**), yet the classifier still achieved strong results, with an accuracy of 92.71% and a balanced accuracy of 92.15% (**Table 3**). While slightly lower than those observed for Diel Phase and Habitat Type, precision, recall and F1-scores remained robust at approximately 0.93 (**Table 3**). The ROC-AUC score (**Figure 7 i**) was 0.99, indicating that the SVM model effectively distinguished between seasons, despite some overlap in soundscape characteristics.

Both Fisher’s Exact test and Chi-Squared test produced highly significant p-values (p << 0.001), with Chi-Squared statistics of 45.43 for Diel Phase, 54.07 for Habitat and 88.59 for Season, indicating that the model’s performance was well beyond random chance for all classification tasks.

**Figure 7:**
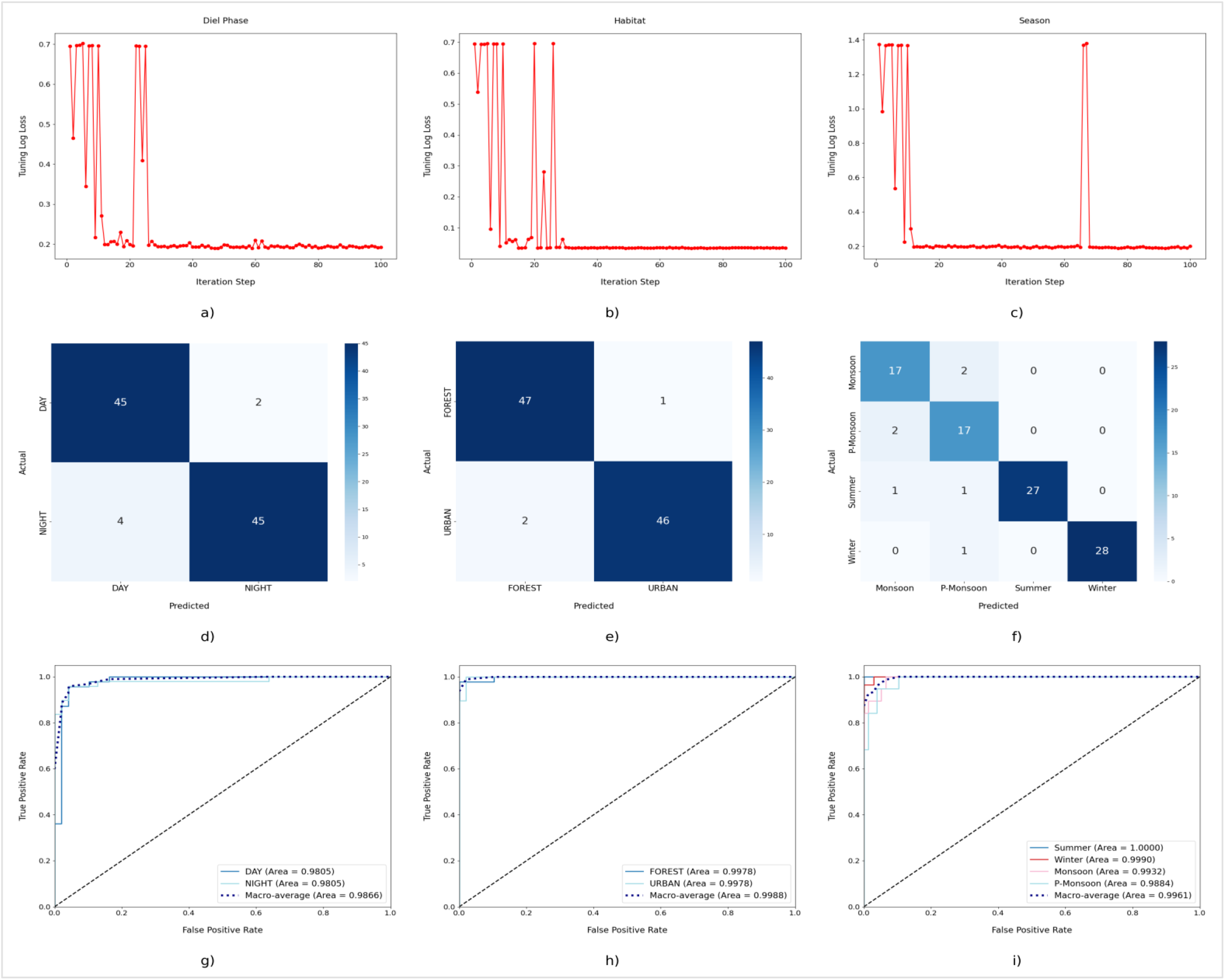
SVM Model’s Performance in Soundscape Classification Across Diel Phase, Habitat and Season. This figure shows the SVM model’s performance in classifying soundscapes across Diel Phase, Habitat and Season (left to right). Panels a)-c) depict the log-loss convergence curves during hyperparameter tuning over 100 iterations for each classification category. Panels d)-f) present confusion matrices, with rows indicating actual classes and columns representing predicted classes for the test set. Panels g)-i) show ROC curves, showing high Area Under the Curve (AUC) values for individual classes and the macro-averaged AUC, suggesting robust model performance across all classification tasks.

**Table 3:**
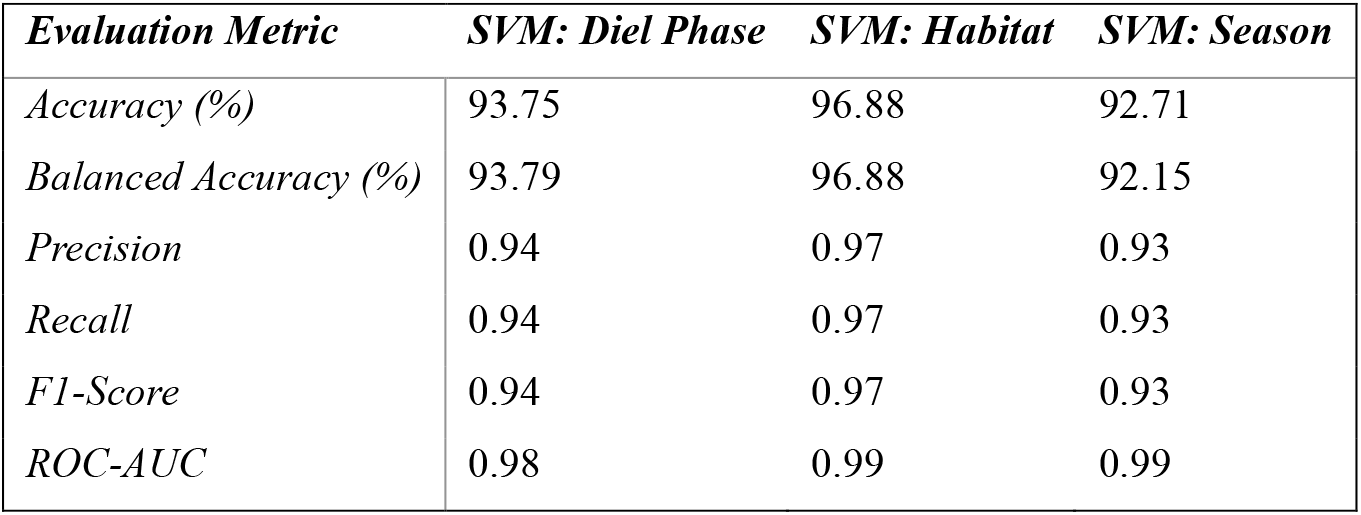
Summary of evaluation metrics for SVM classification across soundscape categories, including Diel Phase, Habitat and Season, utilising all 61 acoustic indices as input features. The model achieved the highest classification performance for Habitat types, with consistently strong results across all categories.

| ***Evaluation Metric*** | ***SVM: Diel Phase*** | ***SVM: Habitat*** | ***SVM: Season*** |
|---|---|---|---|
| *Accuracy (%)* | 93.75 | 96.88 | 92.71 |
| *Balanced Accuracy (%)* | 93.79 | 96.88 | 92.15 |
| *Precision* | 0.94 | 0.97 | 0.93 |
| *Recall* | 0.94 | 0.97 | 0.93 |
| *F1-Score* | 0.94 | 0.97 | 0.93 |
| *ROC-AUC* | 0.98 | 0.99 | 0.99 |

#### 3.3.2 Feature Importance Analysis

For Diel Phase classification, the most influential indices were MFC (Mid-Frequency Cover), EPS_KURT (Kurtosis of Entropy based on the average spectrum), TFSD (Time-Frequency Derivation Index) and BI (Bioacoustics Index) (**Figure 8 a**). For Seasonal classification, the top contributors included ZCR (Zero Crossing Rate), Ht (Temporal Entropy), ROItotal (Total Region of Interest) and BI (**Figure 8 b**). Permuting these key features resulted in a significant accuracy drop of 10-25%, emphasising their critical role in the model. For Habitat classification, NDSI (Normalised Difference Soundscape Index), TFSD and NBPEAKS (Number of Frequency Peaks) were the most important indices (**Figure 8 c**). However, the accuracy drop for these indices was slightly lower, ranging from 5-10%. The analysis revealed that both temporal (e.g., ZCR, Ht) and spectral indices (e.g., TFSD, BI) were essential for distinguishing between soundscape categories. Acoustic indices such as TFSD, BI and ZCR were consistently important across multiple tasks, highlighting their broad utility in soundscape prediction.

**Figure 8:**
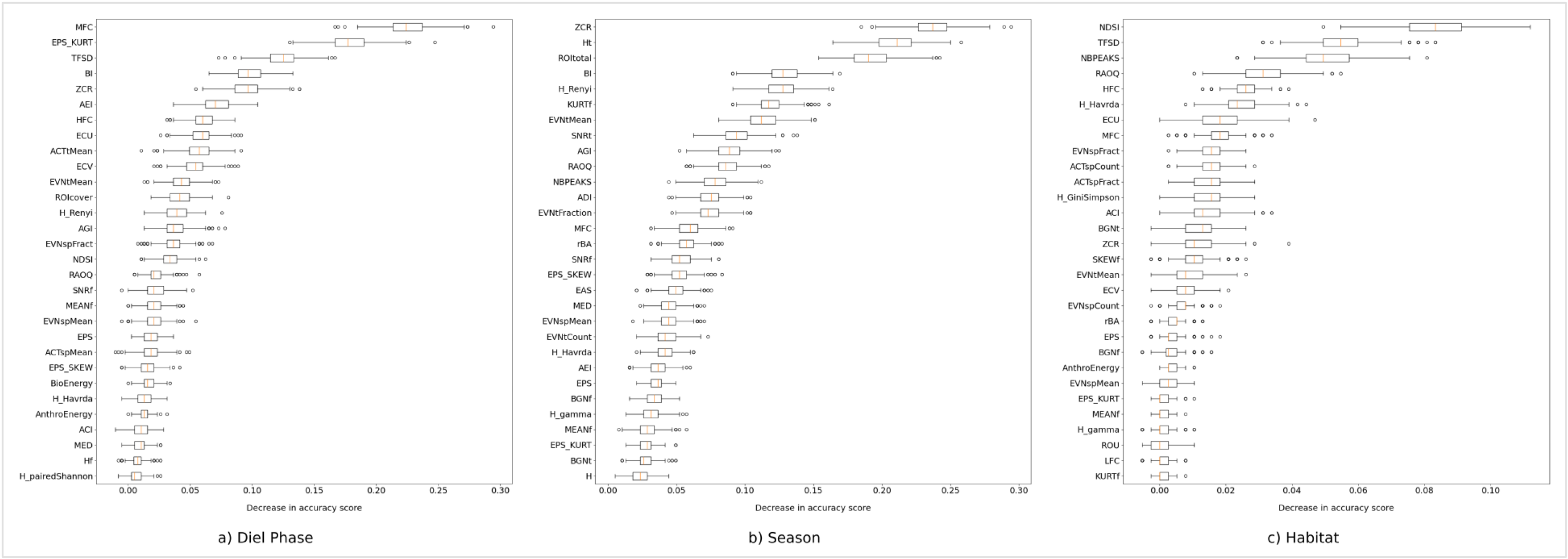
Feature Importance Analysis Across Classification Tasks. This figure shows the results of Permutation Importance analysis for the top 30 acoustic indices across three classification tasks: (a) Diel Phase, (b) Season and (c) Habitat. Features are ranked based on their relative contribution to classification performance. The box plots represents the decrease in mean accuracy score when each feature was randomly permuted 500 times, with larger decreases indicating greater importance. Features with higher importance play a significant role in the classifier’s decision-making process.

## 4. Discussion

This study highlights the potential of soundscapes to function as robust ecological and environmental indicators when they are contextually quantified using acoustic indices and analysed with complementary unsupervised and supervised techniques. Using a suite of 61 acoustic indices for a full annual cycle of passive acoustic recordings within a TDF and a peri-urban habitat, we show that soundscapes accurately reflect meaningful diel and seasonal variations within each habitat, and clear acoustic contrasts between the habitats. These findings contribute in addressing key gaps in ecoacoustic indicator research, specifically the scarcity of such approaches in understudied biomes like TDFs and peri-urban habitats in biodiversity-rich but data-scarce regions. The classification metrics achieved in this study were comparable and in certain cases, outperformed those reported in previous studies within similar context (Bicudo et al., 2023; Bradfer-Lawrence et al., 2019; Do Nascimento et al., 2020; Gómez et al., 2018; Retamosa Izaguirre et al., 2021). This provided a quantitative validation to the presence of ecological signal in the acoustic data. Overall, these results support the idea of not using soundscapes just as simplified biodiversity surrogates, but as complex, multi-dimensional indicators of environmental condition, with clear relevance to long-term monitoring and management of both rapidly urbanising habitats and TDF settings.

Our analytical framework combined unsupervised and supervised techniques, each serving a distinct but complementary purpose. Unsupervised methods allowed us to visualise latent patterns and assess natural groupings in the soundscape data, while supervised approach quantified how reliably soundscapes, as represented by acoustic indices, could be assigned to known ecological categories and identified which aspects of the soundscape contributed most to this separability. On its own, each method offers partial insight but together, they can provide a better understanding – combining pattern discovery with predictive validation. While we do not propose this specific pipeline as a universal standard, the study shows the utility of combining exploratory ordination and clustering with classification and feature importance analyses when evaluating soundscapes as ecological indicators.

### 4.1 Soundscapes as Temporal Ecological Indicators: Diel and Seasonal Dynamics

A major finding of our study is the consistent sensitivity of soundscapes to temporal ecological differences across both habitats. Two of the most basic structuring elements of biological activity are diel and seasonal cycles, which were reliably encoded in soundscape data across all seasons and both habitats, indicating that temporal changes in ecological and environmental conditions are mirrored in changes in soundscapes. This sensitivity is ecologically meaningful as these patterns show the interplay between biological rhythms and environmental changes within ecosystems. For example, the distinct acoustic signatures of diurnal and nocturnal periods reflect well-documented differences in the composition and activity levels of diurnal and nocturnal faunal assemblages across various habitats (Gil and Llusia, 2020; Scarpelli et al., 2023; Singh, 2020). Seasonal changes, on the other hand, influence vegetation structure and composition and modify species’ activity patterns and phenology, thereby affecting both sound propagation and the timing and intensity of biophony (Do Nascimento et al., 2020; Fuller et al., 2015). The ability to track such dynamics without manual observations positions soundscapes as scalable temporal ecological indicators.

Interestingly, PERMANOVA analysis revealed significant interactive effects of time of the day, season and habitat type on soundscape variations, indicating that these factors independently and collectively shape soundscape variability. These must be accounted for in studies on soundscapes while designing the sampling protocols and while drawing inferences from the results, a methodological consideration of utmost importance for practitioners using soundscape as monitoring indicators. The interactive effects were particularly pronounced in the summer season, where distinguishing between day and night soundscapes was slightly less accurate. During summer, both habitats experience drier weather and warmer temperatures, which is known to promote insect acoustic activity both during the day and night creating a more homogenous diel soundscape during this season (Howells et al., 2025; Singh, 2020; Singh and Jain, 2021). This seasonal modulation of diel indicator sensitivity can have important implications, for e.g., taking single-timepoint assessments during summer may underestimate ecological differentiation that would be apparent in other seasons. The stronger seasonal variability observed in the urban habitat, relative to the forest, further suggests the possible influence of anthropogenic factors, which may amplify or modify natural seasonal signals in acoustic data (Liu et al., 2024; Rankin and Axel, 2017). This is again a pattern that itself functions as an indicator of anthropogenic influence on ecological dynamics. In the forest habitat, seasonal clustering accuracy was higher during the day than at night. This could be assigned to the reason that nocturnal soundscapes are often dominated by consistent background sounds such as geophony or low-frequency invertebrate activity.

The obtained results were reinforced by the supervised classification done using SVM, with both the diel and seasonal classification showing very high predictive accuracy over 90%, providing quantitative validation that soundscapes carry reproducible temporal ecological signal. Our findings resonate with previous studies in similar biomes, showing that soundscapes fluctuate not only with daily cycles (Bicudo et al., 2023; Hao et al., 2021; Oliveira et al., 2021; Sangermano, 2022) but also across seasons (Barbaro et al., 2022; Bradfer-Lawrence et al., 2019; Rankin and Axel, 2017), even at fine temporal scales beyond broad seasonal divisions like wet and dry seasons (Liu et al., 2024). The feature importance analysis provided further insight into which aspects of the soundscape were most informative at each temporal scale. For diel classification, key contributors included Mid-Frequency Cover (MFC) and the kurtosis of the Entropy of Spectral Peaks (EPS_KURT). These summary indices capture spectral aspects of the soundscapes, wherein MFC reflects the proportion of sound energy in the medium-frequency range (1-10 kHz) and is often associated with diurnal bird activity or cicadas calls in TDF with a temperate climate (Allen-Ankins et al., 2023; Oliveira et al., 2021; Yip et al., 2021). Entropy of Spectral Peaks (EPS), on the other hand, quantifies the dispersion of spectral maxima across a broad frequency range (0-24 kHz) and has been used to asses diel and seasonal changes in bird and orthopteran activity (Oliveira et al., 2021). The derived metric, EPS_KURT measures the sharpness of this spectral distribution, enabling the detection of acoustic homogenisation or diversity by revealing the concentration or dispersion of spectral peaks. These spectral summary indices proved highly predictive for diel classifications, likely because they effectively capture distribution patterns of acoustic energy corresponding to transitions between diurnal and nocturnal activity. For seasonal classification, however, temporal indices such as Zero-Crossing Rate (ZCR) (Peeters, 2004) and Temporal Entropy (Ht) (Sueur et al., 2009; Towsey, 2017) emerged as the most influential predictors. Ht measures the dispersion of acoustic energy across the time domain and has shown mixed correlations with species diversity, potentially influenced by background noise (Eldridge et al., 2018; Farina and Gage, 2017; Mammides et al., 2017). However, despite the direction of correlation, Ht can track changes in acoustic composition regardless of habitat type, but see (Oliveira et al., 2021). ZCR, unlike traditional diversity indices, acts as a statistical descriptor of temporal signal characteristics, such as noisiness or harmonicity, though it has been underutilised in soundscape studies. (Bormpoudakis et al., 2013) highlighted its utility as a descriptor for habitat types, but our results suggest its greater relevance for temporal classification. This finding indicates that Zero-Crossing Rate effectively captures variations in acoustic richness across multiple taxa, likely reflecting changes in the activity patterns of birds and insects (Eldridge et al., 2018). Identifying these scale-specific dimensions of the soundscape in a way offers concrete, transferable guidance for future monitoring programmes in monsoon-influenced ecosystems, where choosing the right soundscape descriptor for the target ecological scale can be critical.

### 4.2 Soundscapes as Indicators of Habitat Integrity

Our analysis revealed that urban and forest soundscapes indeed harbour unique acoustic signatures of habitat type, implying that soundscapes can act as sensitive indicators of habitat integrity and anthropogenic disturbance, distinguishing habitats that differ significantly in vegetation structure and anthropogenic noise load. For instance, the peri-urban habitat in our study is surrounded by highways, airports and railway tracks, resulting in persistent anthropogenic traffic noise, while Siswan reserve is characterised by rich biophony and poor anthropophony acoustic environment. Differences in vegetation structure, with the urban habitat being more fragmented and open, likely also contribute to variations in sound signal propagation and attenuation (Jain and Balakrishnan, 2012; Royle, 2018; Slabbekoorn, 2004). Together, these contrasts generate soundscapes that differ in both composition and structure and are consistent with previous comparable studies reporting habitat-specific soundscapes along urbanisation gradients (Do Nascimento et al., 2020; Retamosa Izaguirre et al., 2021; Sangermano, 2022; Sethi et al., 2023). The high predictive accuracy achieved when classifying soundscapes by habitat type (balanced accuracy of 96.88%), quantitatively confirms that these acoustic differences are robust and reproducible, highlighting the potential of soundscapes as indicators of habitat condition.

Again, interactive effects were apparent between habitat and diel phase, as diurnal recordings consistently showed better clustering performance than nocturnal recordings. This pattern likely reflect the contrasting acoustic signatures - diurnal urban noise is dominated by anthropophony, including traffic, human voices, and construction sound, whereas nocturnal urban noise is relatively subdued. Conversely, diurnal forest soundscapes are rich in biophony characterised by avian and mammalian sounds (Bradfer-Lawrence et al., 2019; Hao et al., 2021). At night, both habitats showed overlapping soundscapes, particularly during the summer. This overlap is likely driven by an increase in nocturnal insect acoustic activity (as discussed in previous section) that generates a shared acoustic background across habitat types. This has its ecological significance as it indicates that insect acoustic activity levels may be less differentiated by habitat type than diurnal vertebrate activity, suggesting implications for indicator design. Studies which target habitat integrity through passive acoustic monitoring should therefore focus more on diurnal recording windows or explicitly account for diel phase when interpreting indicator outputs.

In our study, Normalised Difference Soundscape Index (NDSI) (Kasten et al., 2012) and Time-Frequency Derivation Index (TFSD) (Aumond et al., 2017) were the most important descriptors of habitat-related soundscape differences. This outcome aligns with expectations, as NDSI has been specifically designed to quantify the balance between anthropogenic noise and biophony, making it particularly effective in urban settings characterised by high levels of human activity (Fairbrass et al., 2017). Although some studies have explored the relationship between NDSI and biodiversity, particularly avian species richness, the results have been mixed (Eldridge et al., 2018; Fuller et al., 2015; Kotian et al., 2024; Machado et al., 2017; Mammides et al., 2017; Retamosa Izaguirre et al., 2021). Similarly, its correlation with insect richness has been investigated with varying success (Ferreira et al., 2018). However, NDSI has consistently proven successful in distinguishing habitat types across diverse biomes (Barbaro et al., 2022; Do Nascimento et al., 2020; Fuller et al., 2015; Gómez et al., 2018; Liu et al., 2024; Sangermano, 2022), reinforcing its utility in ecoacoustic research. Our results align with the use of NDSI for quantifying how strongly soundscapes are dominated by anthropophony versus biophony along an urbanisation gradient. TFSD, on the other hand, is a novel metric that has not been employed in previous ecoacoustic studies. This index is sensitive to temporal variations in sound events and can detect transient anthropophonics activities such as passing vehicles or sporadic machinery noise. By quantifying both temporal and spectral diversity, TFSD complements NDSI in identifying the nuanced acoustic patterns of human-altered landscapes. Collectively, these indices highlight specific dimensions of soundscape structure i.e., constant anthropophony and transient temporal events, which can be very informative for assessing integrity and differentiate human-dominated landscapes from natural ones.

### 4.3 Towards a Multi-Dimensional Soundscape Indicator Framework

Given the inconsistencies in the use and interpretation of acoustic indices across several studies (see reviews Alcocer et al., 2022; Turlington et al., 2024), and the fact that even identical indices have yielded variable results in different contexts (Bradfer-Lawrence et al., 2020; Buxton et al., 2018a; Eldridge et al., 2018; Mammides et al., 2025; Sethi et al., 2023, Sugai et al., 2026), we sought to remain agnostic regarding the use of any single index or small set of indices. Instead, treating the soundscape as a complex ecological trait, we opted to extract a wide range of features, aiming to capture robust, high-level patterns and variations within the soundscapes, ensuring a more holistic and unbiased analysis. Although our analysis identified key indices as particularly influential in predicting diel, seasonal and habitat soundscape classifications, they were not the sole contributors. Numerous other indices, though less prominent in terms of overall predictive power, played significant roles in capturing specific dimensions of the soundscape. This was evident from the decline in accuracy scores when certain indices were excluded after correlation analysis. This reinforces the notion that an extensive suite of acoustic indices, rather than reliance on a select few, is critical if soundscapes are to be used as multi-dimensional ecological indicators. Multiple indices like BI (Bioacoustics Index) (Boelman et al., 2007), TFSD and ZCR demonstrated their utility across multiple classification tasks, highlighting their versatility in both temporal and spectral domains. What sets our study apart is the breadth of indices used and their collective contribution to soundscape characterisation. Unlike most previous studies in this context, which typically employ a limited set of around four indices on an average (ranging from 1 – 13) (Turlington et al., 2024), our analysis incorporated 61 indices, enabling a more detailed understanding of how soundscape structure varied across scales. Interestingly, while commonly used signal complexity or diversity indices such as ACI (Acoustic Complexity Index), ADI (Acoustic Diversity Index), AEI (Acoustic Evenness Index), H (Acoustic Entropy), BI and NDSI have been valuable tools in past studies (Turlington et al., 2024), many of these did not emerge as the most important predictors in our analyses. Instead, lesser-explored indices like ZCR and TFSD showcased their potential to complement or even surpass traditional metrics, especially when studying complex or underrepresented ecosystems like TDF. These results reinforce the need to move away from an overly simplified view of soundscapes and instead adopt exploratory pipelines that accommodate the multidimensionality of acoustic data.

## 5. Conclusion

This study supports the idea that soundscapes are emergent traits generated through the interaction of biophony, geophony and anthropophony, and when quantified using a multi-index framework, differences among soundscapes across space and time can indicate ecological and environmental differences. This study provides data from ecosystems that are poorly represented in ecoacoustic studies: a TDF (ecosystem that is increasingly threatened) and a peri-urban habitat (rapidly expanding). By combining unsupervised and supervised techniques, we showed that soundscapes are highly separable by time of day, season and habitat type and identified the aspects of soundscape that contribute most to this separability. While certain soundscape descriptors emerged as strong predictors, our results emphasise the value of a multi-index framework over reliance on singular soundscape-based features, treating soundscapes as complex, multidimensional ecological traits rather than simplified biodiversity surrogates. These soundscape-derived features are proxies for ecological condition, not direct measures of biodiversity or species composition; their ecological interpretation requires habitat context and interactive effects among diel phase, season and habitat mean that both sampling design and data interpretation must account for multi-factor complexity. Future research should focus on integrating multi-index soundscape descriptors with acoustic annotations, potentially using advanced deep learning methods to automate and enrich these annotations, multi-sensor environmental data and long-term land-use change. Such integrative approaches can help bridge the gap between pattern detection and ecological interpretation, pushing ecoacoustics toward more scalable and meaningful frameworks for monitoring biodiversity and environmental change.

## Acknowledgements

We acknowledge National Supercomputing Mission (NSM) for providing computing resources of ‘PARAM SMRITI’ at NABI, Mohali which is implemented by C-DAC and supported by the Ministry of Electronics and Information Technology (MeitY) and Department of Science and Technology (DST), Government of India. We are thankful to IISER Mohali for their infrastructural support. We are very grateful to BEL members - Aparna, Aryjit and Arusharka for their assistance with the deployment of recorders in the field. MJ is grateful to Rohini Balakrishnan for introducing her to the world of bioacoustics. MJ acknowledges Dan Stowell for conducting the Lorentz Centre full-stack bioacoustics workshop, Leiden during which she conceptualised some ideas presented in this study.

## References

Alcocer, I., Lima, H., Sugai, L.S.M., Llusia, D., 2022. Acoustic indices as proxies for biodiversity: a meta-analysis. Biological Reviews 97, 2209–2236. 10.1111/brv.12890

Allen-Ankins, S., McKnight, D.T., Nordberg, E.J., Hoefer, S., Roe, P., Watson, D.M., McDonald, P.G., Fuller, R.A., Schwarzkopf, L., 2023. Effectiveness of acoustic indices as indicators of vertebrate biodiversity. Ecological Indicators 147, 109937. 10.1016/j.ecolind.2023.109937

Aumond, P., Can, A., De Coensel, B., Botteldooren, D., Ribeiro, C., Lavandier, C., 2017. Modeling Soundscape Pleasantness Using perceptual Assessments and Acoustic Measurements Along Paths in Urban Context. Acta Acustica united with Acustica 103, 430–443. doi:10.3813/AAA.919073

Barbaro, L., Sourdril, A., Froidevaux, J.S.P., Cauchoix, M., Calatayud, F., Deconchat, M., Gasc, A., 2022. Linking acoustic diversity to compositional and configurational heterogeneity in mosaic landscapes. Landsc Ecol 37, 1125–1143. 10.1007/s10980-021-01391-8

Bicudo, T., Llusia, D., Anciães, M., Gil, D., 2023. Poor performance of acoustic indices as proxies for bird diversity in a fragmented Amazonian landscape. Ecological Informatics 77, 102241. 10.1016/j.ecoinf.2023.102241

Boelman, N.T., Asner, G.P., Hart, P.J., Martin, R.E., 2007. MULTI-TROPHIC INVASION RESISTANCE IN HAWAII: BIOACOUSTICS, FIELD SURVEYS, AND AIRBORNE REMOTE SENSING. Ecological Applications 17, 2137–2144. 10.1890/07-0004.1

Bormpoudakis, D., Sueur, J., Pantis, J.D., 2013. Spatial heterogeneity of ambient sound at the habitat type level: ecological implications and applications. Landscape Ecol 28, 495–506. 10.1007/s10980-013-9849-1

Bradfer-Lawrence, T., Bunnefeld, N., Gardner, N., Willis, S.G., Dent, D.H., 2020. Rapid assessment of avian species richness and abundance using acoustic indices. Ecological Indicators 115, 106400. 10.1016/j.ecolind.2020.106400

Bradfer-Lawrence, T., Duthie, B., Abrahams, C., Adam, M., Barnett, R.J., Beeston, A., Darby, J., Dell, B., Gardner, N., Gasc, A., Heath, B., Howells, N., Janson, M., Kyoseva, M.-V., Luypaert, T., Metcalf, O.C., Nousek-McGregor, A.E., Poznansky, F., Ross, S.R.P.-J., Sethi, S., Smyth, S., Waddell, E., Froidevaux, J.S.P., 2024. The Acoustic Index User’s Guide: A practical manual for defining, generating and understanding current and future acoustic indices. Methods in Ecology and Evolution n/a. 10.1111/2041-210X.14357

Bradfer-Lawrence, T., Gardner, N., Bunnefeld, L., Bunnefeld, N., Willis, S.G., Dent, D.H., 2019. Guidelines for the use of acoustic indices in environmental research. Methods Ecol Evol 10, 1796–1807. 10.1111/2041-210X.13254

Buxton, R.T., Agnihotri, S., Robin, V.V., Goel, A., Balakrishnan, R., 2018a. Acoustic indices as rapid indicators of avian diversity in different land-use types in an Indian biodiversity hotspot. JEA 2, 1–1. 10.22261/jea.gwpzvd

Buxton, R.T., McKenna, M.F., Clapp, M., Meyer, E., Stabenau, E., Angeloni, L.M., Crooks, K., Wittemyer, G., 2018b. Efficacy of extracting indices from large-scale acoustic recordings to monitor biodiversity. Conservation Biology 32, 1174–1184. 10.1111/cobi.13119

Do Nascimento, L.A., Campos-Cerqueira, M., Beard, K.H., 2020. Acoustic metrics predict habitat type and vegetation structure in the Amazon. Ecological Indicators 117, 106679. 10.1016/j.ecolind.2020.106679

Dröge, S., Martin, D.A., Andriafanomezantsoa, R., Burivalova, Z., Fulgence, T.R., Osen, K., Rakotomalala, E., Schwab, D., Wurz, A., Richter, T., Kreft, H., 2021. Listening to a changing landscape: Acoustic indices reflect bird species richness and plot-scale vegetation structure across different land-use types in north-eastern Madagascar. Ecological Indicators 120, 106929. 10.1016/j.ecolind.2020.106929

Eldridge, A., Guyot, P., Moscoso, P., Johnston, A., Eyre-Walker, Y., Peck, M., 2018. Sounding out ecoacoustic metrics: Avian species richness is predicted by acoustic indices in temperate but not tropical habitats. Ecological Indicators 95, 939–952. 10.1016/j.ecolind.2018.06.012

Fairbrass, A.J., Rennert, P., Williams, C., Titheridge, H., Jones, K.E., 2017. Biases of acoustic indices measuring biodiversity in urban areas. Ecological Indicators 83, 169–177. 10.1016/j.ecolind.2017.07.064

Farina, A., Gage, S.H., 2017. Ecoacoustics: The Ecological Role of Sounds, Ecoacoustics: The Ecological Role of Sounds. 10.1002/9781119230724

Ferreira, L.M., Oliveira, E.G., Lopes, L.C., Brito, M.R., Baumgarten, J., Rodrigues, F.H., Sousa-Lima, R.S., 2018. What do insects, anurans, birds, and mammals have to say about soundscape indices in a tropical savanna.

Fuller, S., Axel, A.C., Tucker, D., Gage, S.H., 2015. Connecting soundscape to landscape: Which acoustic index best describes landscape configuration? Ecological Indicators 58, 207–215. 10.1016/j.ecolind.2015.05.057

Ghani, B., Klinck, H., Hallerberg, S., 2023. Classification of group-specific variations in songs within House Wren species using machine learning models. Ecological Informatics 74, 101946. 10.1016/j.ecoinf.2022.101946

Gibb, R., Browning, E., Glover-Kapfer, P., Jones, K.E., 2019. Emerging opportunities and challenges for passive acoustics in ecological assessment and monitoring. Methods in Ecology and Evolution 10, 169–185. 10.1111/2041-210X.13101

Gil, D., Llusia, D., 2020. The bird dawn chorus revisited. Coding strategies in vertebrate acoustic communication 45–90.

Gómez, W.E., Isaza, C.V., Daza, J.M., 2018. Identifying disturbed habitats: A new method from acoustic indices. Ecological Informatics 45, 16–25. 10.1016/j.ecoinf.2018.03.001

Hao, Z., Wang, C., Sun, Z., Zhao, D., Sun, B., Wang, H., Konijnendijk Van Den Bosch, C., 2021. Vegetation structure and temporality influence the dominance, diversity, and composition of forest acoustic communities. Forest Ecology and Management 482, 118871. 10.1016/j.foreco.2020.118871

Hill, A.P., Prince, P., Snaddon, J.L., Doncaster, C.P., Rogers, A., 2019. AudioMoth: A low-cost acoustic device for monitoring biodiversity and the environment. HardwareX 6, e00073. 10.1016/j.ohx.2019.e00073

Howells, N., Lees, A.C., Barlow, J., Berenguer, E., Rossi, L.C., Sueur, J., Sullivan, M.J., Gabriel Ramos, Y., Metcalf, O.C., 2025. Temporal patterns of Amazonian insect acoustic activity. Phil. Trans. R. Soc. B 380, 20240337. 10.1098/rstb.2024.0337

Jain, M., Balakrishnan, R., 2012. Does acoustic adaptation drive vertical stratification? A test in a tropical cricket assemblage. Behavioral Ecology 23, 343–354. 10.1093/beheco/arr191

Kasten, E.P., Gage, S.H., Fox, J., Joo, W., 2012. The remote environmental assessment laboratory’s acoustic library: An archive for studying soundscape ecology. Ecological Informatics 12, 50–67. 10.1016/j.ecoinf.2012.08.001

Köppen, W., 1884. Die Wärmezonen der Erde, nach der Dauer der heissen, gemässigten und kalten Zeit und nach der Wirkung der Wärme auf die organische Welt betrachtet. publisher not identified.

Kotian, M., Biniwale, S., Mourya, P., Burivalova, Z., Choksi, P., 2024. Measuring biodiversity with sound: How effective are acoustic indices for quantifying biodiversity in a tropical dry forest? Conservation Science and Practice 6, e13133. 10.1111/csp2.13133

Krijthe, J., 2015.Rtsne: T-Distributed Stochastic Neighbor Embedding using Barnes-Hut Implementation.

Kruskal, J.B., 1964. Multidimensional scaling by optimizing goodness of fit to a nonmetric hypothesis. Psychometrika 29, 1–27. 10.1007/BF02289565

Kułaga, K., Budka, M., 2019. Bird species detection by an observer and an autonomous sound recorder in two different environments: Forest and farmland. PLOS ONE 14, e0211970. 10.1371/journal.pone.0211970

Lahoz-Monfort, J.J., Magrath, M.J.L., 2021. A Comprehensive Overview of Technologies for Species and Habitat Monitoring and Conservation. BioScience 71, 1038–1062. 10.1093/biosci/biab073

Liu, L., Yang, X., Yan, J., Zhang, W., Ke, Y., Zhang, T., Yin, S., 2024. Soundscapes in Urban Green Spaces of a Megacity Across an Urban–Rural Gradient: A Case Study of Shanghai. Forests 15, 1868. 10.3390/f15111868

Machado, R.B., Aguiar, L., Jones, G., 2017. Do acoustic indices reflect the characteristics of bird communities in the savannas of Central Brazil? Landscape and Urban Planning 162, 36–43. 10.1016/j.landurbplan.2017.01.014

Mammides, C., Goodale, E., Dayananda, S.K., Kang, L., Chen, J., 2017. Do acoustic indices correlate with bird diversity? Insights from two biodiverse regions in Yunnan Province, south China. Ecological Indicators 82, 470–477. 10.1016/j.ecolind.2017.07.017

Mammides, C., Wuyuan, P., Huang, G., Sreekar, R., Ieronymidou, C., Jiang, A., Goodale, E., Papadopoulos, H., 2025. The combined effectiveness of acoustic indices in measuring bird species richness in biodiverse sites in Cyprus, China, and Australia. Ecological Indicators 170, 113105. 10.1016/j.ecolind.2025.113105

Newbold, T., Hudson, L.N., Hill, S.L.L., Contu, S., Lysenko, I., Senior, R.A., Börger, L., Bennett, D.J., Choimes, A., Collen, B., Day, J., De Palma, A., Díaz, S., Echeverria-Londoño, S., Edgar, M.J., Feldman, A., Garon, M., Harrison, M.L.K., Alhusseini, T., Ingram, D.J., Itescu, Y., Kattge, J., Kemp, V., Kirkpatrick, L., Kleyer, M., Correia, D.L.P., Martin, C.D., Meiri, S., Novosolov, M., Pan, Y., Phillips, H.R.P., Purves, D.W., Robinson, A., Simpson, J., Tuck, S.L., Weiher, E., White, H.J., Ewers, R.M., Mace, G.M., Scharlemann, J.P.W., Purvis, A., 2015. Global effects of land use on local terrestrial biodiversity. Nature 520, 45–50. 10.1038/nature14324

Ng, M.-L., Butler, N., Woods, N., 2018. Soundscapes as a surrogate measure of vegetation condition for biodiversity values: A pilot study. Ecological Indicators 93, 1070–1080. 10.1016/j.ecolind.2018.06.003

Oliveira, E.G., Ribeiro, M.C., Roe, P., Sousa-Lima, R.S., 2021. The Caatinga Orchestra: Acoustic indices track temporal changes in a seasonally dry tropical forest. Ecological Indicators 129, 107897. 10.1016/j.ecolind.2021.107897

Pedregosa, F., Varoquaux, G., Gramfort, A., Michel, V., Thirion, B., Grisel, O., Blondel, M., Prettenhofer, P., Weiss, R., Dubourg, V., Vanderplas, J., Passos, A., Cournapeau, D., Brucher, M., Perrot, M., Duchesnay, E., 2011. Scikit-learn: Machine Learning in Python. Journal of Machine Learning Research 12, 2825–2830.

Peeters, G., 2004. A large set of audio features for sound description (similarity and classification) in the CUIDADO project.

Pijanowski, B.C., Villanueva-Rivera, L.J., Dumyahn, S.L., Farina, A., Krause, B.L., Napoletano, B.M., Gage, S.H., Pieretti, N., 2011. Soundscape Ecology: The Science of Sound in the Landscape. BioScience 61, 203–216. 10.1525/bio.2011.61.3.6

Quinn, C.A., Burns, P., Hakkenberg, C.R., Salas, L., Pasch, B., Goetz, S.J., Clark, M.L., 2023. Soundscape components inform acoustic index patterns and refine estimates of bird species richness. Front. Remote Sens. 4, 1156837. 10.3389/frsen.2023.1156837

R Core Team, 2023.R: A language and environment for statistical computing.

Rankin, L., Axel, A.C., 2017. Biodiversity Assessment in Tropical Biomes using Ecoacoustics: Linking Soundscape to Forest Structure in a Human-dominated Tropical Dry Forest in Southern Madagascar, in: Farina, A., Gage, S.H. (Eds.), Ecoacoustics. Wiley, pp. 129–145. 10.1002/9781119230724.ch8

Retamosa Izaguirre, M., Barrantes-Madrigal, J., Segura Sequeira, D., Spínola-Parallada, M., Ramírez-Alán, O., 2021. It is not just about birds: what do acoustic indices reveal about a Costa Rican tropical rainforest? Neotropical Biodiversity 7, 431–442. 10.1080/23766808.2021.1971042

Retamosa Izaguirre, M.I., Ramírez-Alán, O., 2018. Acoustic indices applied to biodiversity monitoring in a Costa Rica dry tropical forest. JEA 2, 1–1. 10.22261/jea.tnw2np

Royle, J.A., 2018. Modelling sound attenuation in heterogeneous environments for improved bioacoustic sampling of wildlife populations. Methods in Ecology and Evolution 9, 1939–1947. 10.1111/2041-210X.13040

Sangermano, F., 2022. Acoustic diversity of forested landscapes: Relationships to habitat structure and anthropogenic pressure. Landscape and Urban Planning 226, 104508. 10.1016/j.landurbplan.2022.104508

Scarpelli, M.D.A., Roe, P., Tucker, D., Fuller, S., 2023. Soundscape phenology: The effect of environmental and climatic factors on birds and insects in a subtropical woodland. Science of The Total Environment 878, 163080. 10.1016/j.scitotenv.2023.163080

Sethi, S.S., Bick, A., Ewers, R.M., Klinck, H., Ramesh, V., Tuanmu, M.-N., Coomes, D.A., 2023. Limits to the accurate and generalizable use of soundscapes to monitor biodiversity. Nat Ecol Evol 7, 1373–1378. 10.1038/s41559-023-02148-z

Sethi, S.S., Jones, N.S., Fulcher, B.D., Picinali, L., Clink, D.J., Klinck, H., Orme, C.D.L., Wrege, P.H., Ewers, R.M., 2020. Characterizing soundscapes across diverse ecosystems using a universal acoustic feature set. Proc. Natl. Acad. Sci. U.S.A. 117, 17049–17055. 10.1073/pnas.2004702117

Singh, J.S., Chaturvedi, R.K., 2017. Diversity of Ecosystem Types in India: A Review. Proceedings of the Indian National Science Academy 92. 10.16943/ptinsa/2017/49027

Singh, R., 2020. Examining the effect of environmental factors on acoustic signalling of a nocturnal ensiferan insect (PhD thesis). IISER Mohali.

Singh, R., Jain, M., 2021. Variation in call types, calling activity patterns and relationship between call frequency and body size in a field cricket, *Acanthogryllus asiaticus*. Bioacoustics 30, 284–302. 10.1080/09524622.2020.1720817

Siyum, Z.G., 2020. Tropical dry forest dynamics in the context of climate change: syntheses of drivers, gaps, and management perspectives. Ecological Processes 9, 25. 10.1186/s13717-020-00229-6

Slabbekoorn, H., 2004. Habitat-dependent ambient noise: consistent spectral profiles in two African forest types. J Acoust Soc Am 116, 3727–3733. 10.1121/1.1811121

Stowell, D., Sueur, J., 2020. Ecoacoustics: acoustic sensing for biodiversity monitoring at scale. Remote Sens Ecol Conserv 6, 217–219. 10.1002/rse2.174

Sueur, J., Farina, A., 2015. Ecoacoustics: the Ecological Investigation and Interpretation of Environmental Sound. Biosemiotics 8, 493–502. 10.1007/s12304-015-9248-x

Sueur, J., Farina, A., Gasc, A., Pieretti, N., Pavoine, S., 2014. Acoustic Indices for Biodiversity Assessment and Landscape Investigation. Acta Acustica united with Acustica 100, 772–781. 10.3813/AAA.918757

Sueur, J., Pavoine, S., Hamerlynck, O., Duvail, S., 2009. Rapid Acoustic Survey for Biodiversity Appraisal. PLOS ONE 3, e4065. 10.1371/journal.pone.0004065

Sugai, L.S.M., Silva, T.S.F., Ribeiro, J.W., Llusia, D., 2019. Terrestrial Passive Acoustic Monitoring: Review and Perspectives. BioScience 69, 15–25. 10.1093/biosci/biy147

Sugai, L. S. M., Balantic, C., Clink, D. J., Ramesh, V., Kahl, S., Klinck, H., & Wood, C. M. (2026). Acoustic indices are not useful for biodiversity research. Methods in Ecology and Evolution, 17, 1506–1518. 10.1111/2041-210x.70285

Toomey, D., 2017. Jupyter for data science : exploratory analysis, statistical modeling, machine learning, and data visualization with Jupyter. Packt Pub.

Towsey, M.W., 2017. The calculation of acoustic indices derived from long-duration recordings of the natural environment. Retrieved from.

Turlington, K., Suárez-Castro, A.F., Teixeira, D., Linke, S., Sheldon, F., 2024. Exploring the relationship between the soundscape and the environment: A systematic review. Ecological Indicators 166, 112388. 10.1016/j.ecolind.2024.112388

Tyler, C.L., Kowalewski, M., 2014. Utility of Marine Benthic Associations as a Multivariate Proxy of Paleobathymetry: A Direct Test from Recent Coastal Ecosystems of North Carolina. PLOS ONE 9, 1–15. 10.1371/journal.pone.0095711

Ullah, B., Kamran, M., Rui, Y., 2022. Predictive Modeling of Short-Term Rockburst for the Stability of Subsurface Structures Using Machine Learning Approaches: t-SNE, K-Means Clustering and XGBoost. Mathematics 10, 449. 10.3390/math10030449

Ulloa, J.S., Haupert, S., Latorre, J.F., Aubin, T., Sueur, J., 2021. scikit-maad: An open-source and modular toolbox for quantitative soundscape analysis in Python. Methods Ecol Evol 12, 2334–2340. 10.1111/2041-210X.13711

Van Der Maaten, L., Hinton, G., 2008. Visualizing data using t-SNE. Journal of Machine Learning Research 9, 2579–2625.

Yip, D.A., Mahon, C.L., MacPhail, A.G., Bayne, E.M., 2021. Automated classification of avian vocal activity using acoustic indices in regional and heterogeneous datasets. Methods in Ecology and Evolution 12, 707–719. 10.1111/2041-210X.13548

