## Supplementary Information for "Soundscapes as indicators of ecological and environmental differences across spatiotemporal scales: a view from the tropics"

**Figures**

**Figure S1: Overview of the Methodology Involved in Soundscape Analysis**

This diagram outlines the workflow for analysing soundscapes in this study, beginning with data collection and the extraction of acoustic indices. Unsupervised visualisation techniques and statistical approaches assess diel, seasonal and habitat-related patterns, while supervised classification using Support Vector Machines evaluates the predictive power of acoustic indices. Model performance is quantified using multiple evaluation metrics such as accuracy, balanced accuracy, F1-Score and ROC-AUC.

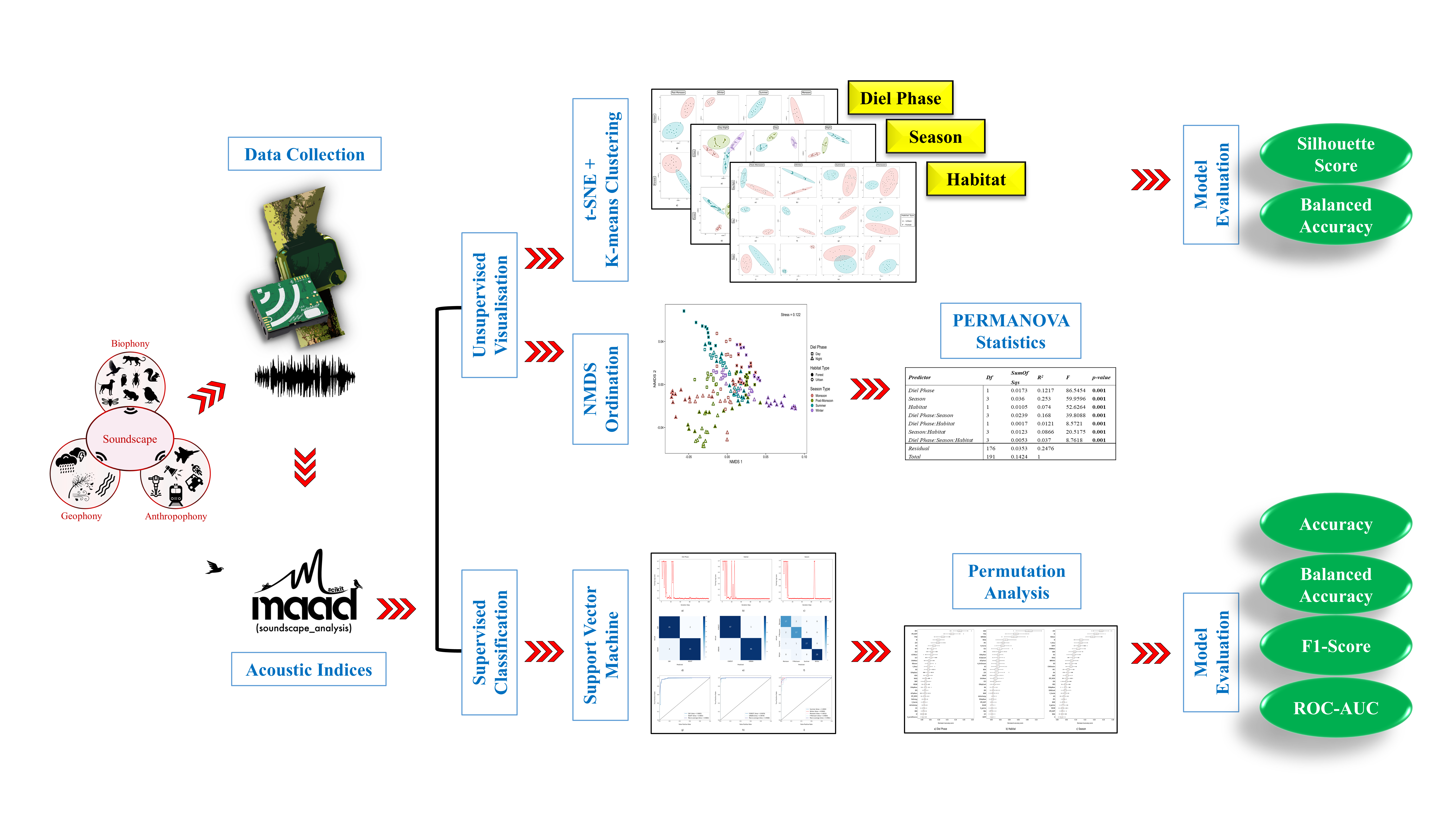

**Figure S2: Spearman Correlation Heatmap of Acoustic Indices**

This figure presents a heatmap of the 61 acoustic indices, showing their pairwise correlations based on Spearman’s correlation coefficient. The colour gradient indicates the magnitude and direction of correlation, with red representing positive correlations and blue indicating negative correlations. Indices with a correlation coefficient exceeding 0.75 are outlined with a yellow border.

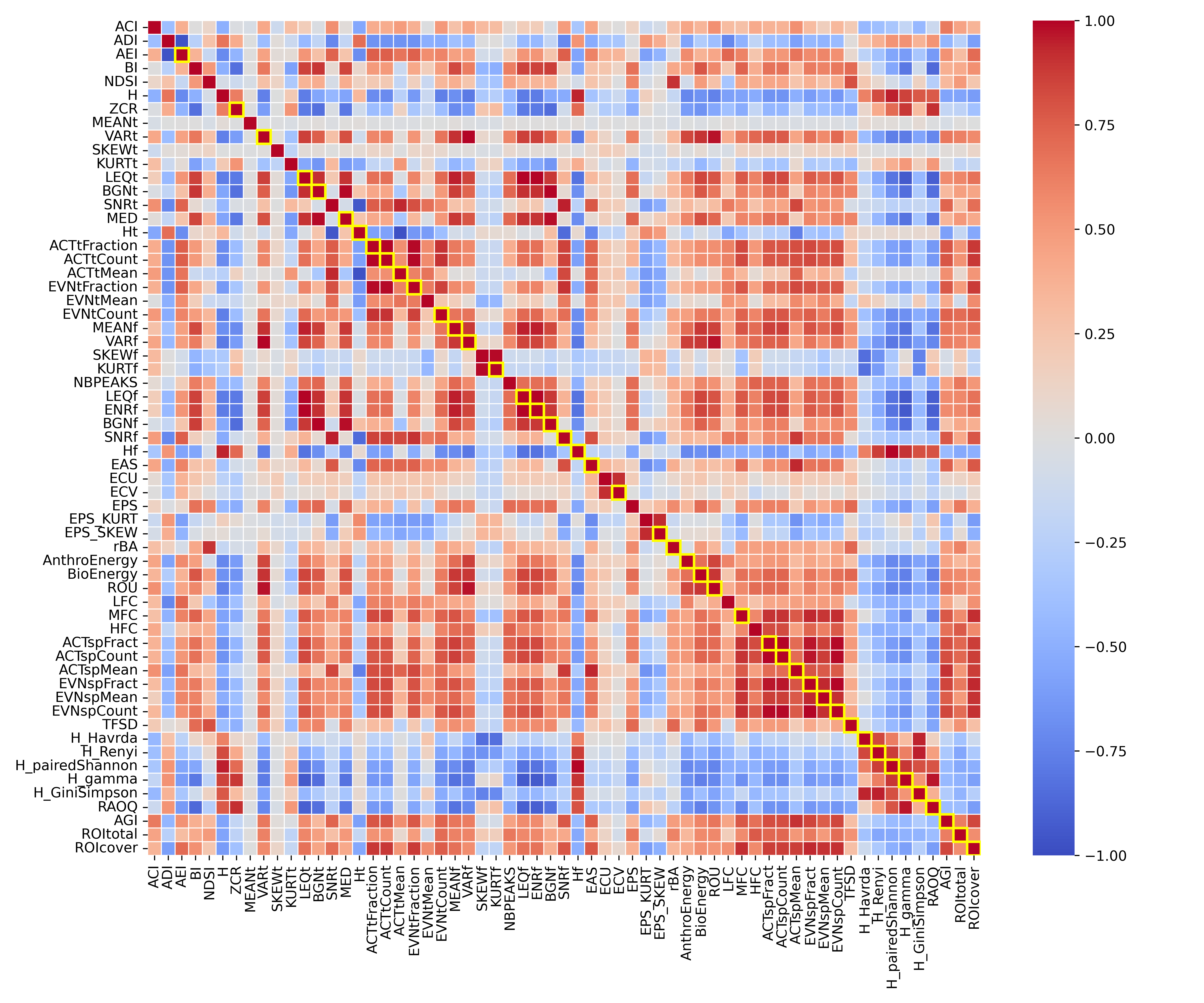

**Tables**

**Table S1**: Summary of 61 acoustic indices extracted using scikit-maad. For detailed descriptions, refer to the scikit-maad documentation (<https://scikit-maad.github.io/>).

| **Temporal Acoustic Index** |  |
| --- | --- |
| ACTtCount, ACTtFraction, ACTtMean | Acoustic activity index in temporal domain |
| BGNt | Background Noise energy in temporal domain |
| EVNtCount, EVNtFraction, EVNtMean | Acoustic event index from an audio signal |
| Ht | Temporal entropy |
| LEQt | Equivalent Continuous Sound level in temporal domain |
| MEANt, VARt, SKEWt, KURTt | First four moments – Mean, Variance, Skewness & Kurtosis of an audio signal |
| MED | Median of the envelope |
| SNRt | Signal-to-Noise Ratio in temporal domain |
| ZCR | Zero Crossing Rate |
| **Spectral Acoustic Index** | |
| ACI | Acoustic Complexity Index |
| ACTspCount, ACTspFract, ACTspMean | Acoustic activity index in spectral domain |
| ADI | Acoustic Diversity Index |
| AEI | Acoustic Evenness Index |
| AGI | Acoustic Gradient Index |
| AnthroEnergy, BioEnergy, NDSI, rBA | Normalised Difference Soundscape Index |
| BI | Bioacoustics Index |
| EAS, ECU, ECV, EPS, EPS_KURT, EPS_SKEW | Different entropies based on the average spectrum, its variance, and its maxima |
| ENRf, BGNf, SNRf | Background Noise energy and Signal-to-Noise ratio in spectral domain |
| EVNspCount, EVNspFract, EVNspMean | Acoustic event index from a spectrogram |
| H_gamma, H_GiniSimpson, H_Havrda, H_pairedShannon, H_Renyi | Entropy calculated using different methods |
| Hf | Spectral entropy |
| LEQf | Equivalent Continuous Sound level in spectral domain |
| LFC, MFC, HFC | Spectral cover for low, medium & high frequency bands |
| MEANf, VARf, SKEWf, KURTf | First four moments – Mean, Variance, Skewness & Kurtosis of a spectrogram |
| NBPEAKS | Number of frequency peaks |
| RAOQ | Rao’s Quadratic entropy |
| ROItotal, ROIcover | Regions Of Interest index |
| ROU | Roughness |
| TFSD | Time frequency derivation index |
| **Spectro-temporal acoustic index** | |
| H | Acoustic entropy (Ht*Hf) |

**Table S2**: Summary of evaluation metrics for SVM classification across all soundscape categories – Diel Phase, Habitat, and Season – after removing highly correlated features from the original 61 acoustic indices. The model's performance declined slightly across all categories, with Habitat classification still showing the strongest results.

| **Evaluation Metric** | **SVM: Diel Phase** | **SVM: Habitat** | **SVM: Season** |
| --- | --- | --- | --- |
| Accuracy (%) | 88.54 | 94.79 | 92.71 |
| Balanced Accuracy (%) | 88.51 | 94.79 | 92.15 |
| Precision | 0.89 | 0.95 | 0.94 |
| Recall | 0.89 | 0.95 | 0.93 |
| F1-Score | 0.89 | 0.95 | 0.93 |
| ROC-AUC | 0.95 | 0.98 | 0.99 |

**2. Methodology (Supplementary Info)**

**2.1 Study Area**

IISER campus, as many other urban spaces, is currently witnessing significant changes in terms of infrastructural developments both within its premises and in the surrounding areas. Situated amidst various educational institutions, commercial centres and residential neighbourhoods, the campus finds itself in close proximity to key transportation hubs such as National Highway 5, SAS Nagar Railway Station, SBS International Airport and the 12 Wing Air Force base. These factors are expected to collectively contribute to elevated levels of persistent anthropogenic noise in the region, including traffic noise, train movement and aircraft operations. Despite the urban context, the campus maintains patches of green spaces, including open and shaded gardens, closed-canopy woodlands and areas dominated by ornamental shrubs. Notable plant species include *Acacia nilotica, Callistemon sp.*, *Chukrasia tabularis,* *Ficus religiosa*, *Leucaena leucocephala*, *Monoon longifolium*, *Morus alba*, *Morus nigra*, *Populus deltoides* and *Psidium guajava* (Yambem et al., 2021), which provide habitat for a variety of urban-adapted wildlife, particularly insects, birds and small mammals. In stark contrast, the Siswan Reserve features sloping and undulating terrain, with a mosaic of dense tree cover, water bodies, grassland patches and adjoining forest areas. It supports a diverse array of flora such as *Acacia catechu, Acacia modesta, Alloteropsis cimicina, Anogeissus latifolia, Butea monosperma, Cassia fistula, Dalbergia sissoo, Dendrocalamus strictus, Dichanthium annulatum, Lantana camera, Mallotus philippensis, Tectona grandis* and *Tinospora sinensis* that provide an undisturbed habitat for a wide variety of avian, mammalian as well as entomofauna. The soundscape of Siswan is expected to be of a pristine forest habitat with minimal anthropophonic components. By choosing study locations within the same broad biogeographic zone, we aimed to minimise confounding effects of geographical differences in species richness among acoustically active taxa, which could independently alter soundscape characteristics.

**2.2 Recording Protocol**

At IISER Mohali, recorders were positioned at the East Gate (EG) and the Central Analytical Facility (CAF), approximately 500 metres apart, while in the Siswan Reserve Forest, they were placed at SITE 01 (S01) and SITE 02 (S02), roughly 1 km apart. These distances were chosen to minimise overlap between recorded soundscapes and maintain independence of data from each device (Darras et al., 2018). Both sites in Siswan were carefully selected to be sufficiently distant from major anthropogenic noise sources such as roads and railway tracks, ensuring minimal direct disturbance. However, occasional low-intensity air traffic noise could not be entirely ruled out, although such instances were rare and only sporadically detected during aural inspections of the recordings. Heavy rainfall and the overflow of the Siswan dam rendered the Siswan Reserve inaccessible in July 2023. Consequently, recordings from IISER during this month were excluded to maintain dataset consistency across habitats. Additionally, the recorder at SITE 02 malfunctioned in August 2023, leaving data from only one site for that month. For all other months, the devices functioned well. However, since our approach involved analysing the entire soundscape, we didn’t filter out recordings with high levels of geophony (wind, rain) or anthropophony, unlike some other studies (Bormpoudakis et al., 2013; Pieretti et al., 2015), as these components are essential for capturing the whole acoustic environment (Bradfer‐Lawrence et al., 2019). All recordings were stored in WAV format on 64 GB microSD cards, which were periodically transferred to an external hard drive for secure storage and processing. Regular checks were performed to ensure data integrity and monitor battery life throughout the study. Data were organised into directories based on location and recording period, facilitating systematic analysis in subsequent stages.

**2.3 Extraction of Acoustic Indices**

The audio files were processed in batches using the high-performance computing cluster, PARAM Smriti, hosted at the neighbouring National Agri-Food Biotechnology Institute. The single spectro-temporal index, acoustic entropy (H), was derived as the product of temporal entropy (Ht) and spectral entropy (Hf), and was separately incorporated into the analysis. For the remaining indices, we applied the functions *all_temporal_alpha_indices* and *all_spectral_alpha_indices* from the *features* module in the *maad* library. Instead of manually fine-tuning parameters for each dataset, which could introduce bias and subjectivity, the default parameter settings provided by the library were adopted for consistency.

**Hierarchical averaging strategy:** For each index, values from the four 10-minute recordings within each hour were averaged to generate a single data point representing that hour. Thus, for each day, we obtained 24 data points corresponding to the 24 hours. These hourly values were then averaged across 7 to 9 consecutive recording days per month for each recording site, depending on data availability. To further minimise localised variability, we also averaged the indices across the two sites within each habitat. To examine seasonal patterns, we grouped months into categories based on the Indian Meteorological Department’s classification: Winter (December, January, February), Summer (March, April, May), Monsoon (June, July, August, September) and Post-monsoon (October, November). Monthly indices were then averaged within these seasonal categories. To explore day-night contrasts, hourly values were categorised into Day (7:00–18:00) and Night (18:00–7:00) classes, based on local sunrise and sunset timings.

**2.4 Data Visualisation and Analyses**

***2.4.1 t-SNE & K-means Clustering***

**t-SNE** operates by generating a probability distribution over pairs of points in the high-dimensional space, assigning higher probabilities to nearby points and lower probabilities to distant ones. A corresponding probability distribution is then constructed in the reduced space and the algorithm minimises the Kullback-Leibler divergence between the two distributions to create an optimal low-dimensional representation of the data. Prior to applying t-SNE, all indices were normalised using z-scores to ensure equal weighting across variables. The t-SNE algorithm was run with 1000 iterations and the hyperparameter *perplexity*, which controls the balance between local and global aspects of the data, was tuned for each specific analysis.

**K-means** is an unsupervised machine learning algorithm that partitions data into K clusters, ensuring that points within the same cluster are more similar to one another than to those in different clusters (Hartigan and Wong, 1979). The algorithm initialises with K random centroids, assigns points to the nearest centroid and iteratively updates the centroids by minimising the within-cluster sum of squares (Likas et al., 2003). Although K-means is unsupervised, we approached the analysis with predefined expectations for the number of clusters in specific scenarios such as: two clusters for diel variation (Day & Night), four for seasonal variation (Post-Monsoon, Winter, Summer & Monsoon) and two for spatial variation (Urban & Forest). To validate our assumptions and determine the optimal number of clusters (K), we employed the elbow method (Bholowalia, 2014). This approach involves plotting the within-cluster sum of squares against the number of clusters, identifying the "elbow point" where the reduction in variance begins to plateau as the optimal K. In most cases, the optimal number of clusters aligned with our predefined expectations. However, in cases of ambiguity, we relied on the silhouette score, which quantifies clustering quality by comparing how similar each point is to its own cluster compared to other clusters (Rousseeuw, 1987). Higher silhouette scores indicate more well-defined clusters. Beyond its traditional use for determining K, we also used it to fine-tune the *perplexity* parameter. When using the *kmeans()* function for clustering, K was set as the number of *centres.* The specific analyses details are described below.

*2.4.1.1 Diel Variation*

t-SNE and K-means were applied separately for each of the four seasons and two habitats, with perplexity values tuned within the range of 5-7. The perplexity range depended on the number of sample points available for the analysis.

*2.4.1.2 Seasonal Variation*

Seasonal patterns within both habitats were analysed using perplexity values ranging from 5-31. Additionally, day and night data were analysed separately within each habitat to account for potential diel effects in seasonal soundscapes.

*2.4.1.3 Spatial Variation*

To investigate spatial differences between urban and forest habitats, the methodology was applied separately for each season, with perplexity tuned between 5-15. Separate analyses were also conducted for day and night to explore potential temporal effects on spatial variation.

***2.4.2 NMDS & PERMANOVA***

**NMDS** is a non-linear ordination technique that operates on rank dissimilarities (Kruskal, 1964), enabling visualisation of global relationships among soundscapes across seasons, habitats and diel phases. Before conducting the analysis, all mean acoustic indices were z-score normalised and a logarithmic transformation was applied to handle potential negative values. The *‘Bray-Curtis’* dissimilarity index was chosen as the distance metric, calculated via the *vegdist()* function. It is a well-established measure for quantifying community differences in ecological studies (Rigotti et al., 2019) and was chosen here for its ability to capture overall dissimilarity across soundscapes based on acoustic indices.

**PERMANOVA**, a non-parametric test partitions the variance in a dissimilarity matrix across explanatory variables and evaluates statistical significance using permutations (Anderson, 2017).	We implemented PERMANOVA using the *adonis2()* function, running 999 permutations (default) to compute key statistics, including R-squared values (which explain the proportion of variance attributed to each factor or interaction), pseudo-F statistics and p-values. A p-value below 0.05 was taken to indicate significant contributions of a factor or interaction to the observed dissimilarity in soundscapes.

***2.4.3 Predictive Power of Acoustic Indices***

**SVM** is a state-of-the-art machine learning algorithm that classifies data by identifying an optimal hyperplane (decision boundary) in a high-dimensional feature space, aiming to maximise the margin between classes (Cortes and Vapnik, 1995). Its ability to handle both linearly and non-linearly separable data makes it particularly well-suited for acoustic indices, which may exhibit complex inter-relationships. Additionally, SVM is highly effective for smaller datasets and scenarios with a limited number of classes, providing superior generalisation compared to many other classification algorithms.

The dataset comprised the same acoustic indices as derived earlier, however, in this case, monthly values were not averaged by season to increase the overall sample size. To ensure an unbiased evaluation, the dataset was divided into training (80%) and test (20%) subsets, with stratification applied to preserve the original class distribution (diel phase, season, or habitat type) across both sets. Feature scaling was performed exclusively on the training data to prevent data leakage into the test set. Additionally, for cases of class imbalance, higher weights were assigned to underrepresented classes in the training data to mitigate bias during classification.

*2.4.3.1 SVM Model & Hyperparameter Tuning*

A search space was defined for optimising key hyperparameters, including the regularisation parameter (*C*), *kernel* type and *gamma*. The *C* parameter controlled the balance between maximising the margin and minimising classification error, while the *kernel* type (linear, polynomial, or radial basis function) determined the transformation of the data into a higher-dimensional space. The *gamma* parameter, which acts as the kernel coefficient, influenced the decision boundary by adjusting the impact of individual data points for non-linear kernels. Hyperparameter tuning was performed using Bayesian optimisation (Wu et al., 2019), implemented through the *BayesSearchCV()* function in the *scikit-optimize* library. This approach iteratively refined the search space by prioritising hyperparameter combinations that showed potential for improved model performance based on prior evaluations. The optimisation process consisted of 100 iterations with 10-fold cross-validation and log-loss (cross-entropy loss) was used as the performance metric. Log-loss was chosen to penalise both incorrect predictions and predictions with low confidence, ensuring the model's outputs were both accurate and reliable.

*2.4.3.2 Model Evaluation*

After training the SVM model with the optimal hyperparameters, we evaluated it on the test set using several metrics. These included:

- **Accuracy**: Overall proportion of correct predictions.
- **Balanced accuracy**: To account for class imbalance by averaging the proportions of correct predictions for each class.
- **Precision**: Accuracy of positive predictions.

$$Precision=\frac{True Positive}{True Positive+False Positive}$$

- **Recall**: Of the actual positives, how many can be detected (true positive rate).

$$Recall= \frac{True Positive}{True Positive+False Negative}$$

- **F1-Score**: The harmonic mean of precision and recall, balancing concerns for both false positives and false negatives.

$$F1=2 \frac{Precision.Recall}{Precision+Recall}$$

- **ROC-AUC** (Area Under the Receiver Operating Characteristic Curve): ROC curve has true positive rate and false positive rate as its axes and the area under this curve [0,1] summarises the performance of a model over a series of classification thresholds (Yang and Berdine, 2017).

To further validate the results, the statistical significance of the classification accuracy was tested against chance level using Fisher’s Exact Test and the Chi-Squared Test of Independence, implemented through the *stats* module in the *scipy* library.

*2.4.3.3 Correlation Analysis*

To evaluate the effect of feature redundancy, a correlation matrix was computed for all 61 acoustic indices and features with a Spearman’s correlation coefficient exceeding 0.75 were excluded. This process was implemented to investigate whether highly correlated features contributed to noise or overfitting, thereby impacting model performance. The classification pipeline was then re-executed using the reduced feature set and the results were compared to those obtained with the full feature set to assess whether the inclusion of correlated features enhanced or degraded the model's performance.

*2.4.3.4 Feature Importance Analysis*

This approach evaluates feature importance by randomly shuffling individual features and observing the resulting decline in model accuracy. Features that cause a large decrease in accuracy are considered critical for the classification. The analysis was conducted using the *permutation_importance()* function from the *inspection* module in *sklearn*, with 500 permutations performed to ensure the robustness of the results.

**3. Results (Supplementary Info)**

**3.3 Supervised Classification of Soundscapes and Feature Importance**

*3.3.1 Hyperparameter Tuning*

**Figure 7 (a-c)** shows the tuning log-loss curves for each soundscape classification category: Diel Phase, Habitat and Season. In all cases, log-loss steadily declined after approximately 20-30 iterations, with final values falling below 0.2 across all categories. Habitat classification achieved the lowest log-loss at 0.03, reflecting a highly accurate and confident model. For Seasons (**Figure 7 c**), the curve showed greater variability before stabilising at a consistent log-loss value. This progressive reduction in log-loss indicates that the Bayesian optimisation process effectively fine-tuned the hyperparameters. The optimal hyperparameters included a linear *kernel* for all classification tasks, with the cost regularisation parameter set at 0.48 for Diel Phase, 0.41 for Habitat and 6.96 for Season. The higher value of *C* for Season suggests the model required greater complexity to account for subtler seasonal variations. These carefully tuned parameters ensured a balance between model complexity and generalisation, enabling the SVM models to achieve strong performance without overfitting.

*3.3.2 Correlation Analysis*

In machine learning, redundant features arising from high correlations can lead to overfitting and compromise the model's ability to generalise to unseen data. To address this, we calculated the Spearman correlation coefficients between all features (**Figure S2**) and excluded those with a correlation coefficient exceeding 0.75 (marked with a yellow border). Although this threshold is widely used, it is somewhat arbitrary, reflecting a trade-off between reducing redundancy and retaining valuable information (Dormann et al., 2013). Following the removal of highly correlated features, the SVM classifier was re-trained and its performance was re-evaluated. The reduced feature set resulted in a noticeable decrease in performance across all three classification tasks. For Diel Phase classification, balanced accuracy dropped from 93.79% to 88.51% and ROC-AUC decreased from 0.98 to 0.95 (**Table S2**). Similarly, balanced accuracy for Habitat classification dropped to 94.79%, while Season classification performance remained unchanged (**Table S2**). Other metrics, including precision and recall, also showed a decline. These results indicate that retaining correlated features can enhance the model's ability to define decision boundaries, as such features may capture distinct aspects of data variability. Removing them can result in the loss of critical information, whereas their inclusion strengthens the model's overall predictive power.

**References**

Anderson, M.J., 2017. Permutational Multivariate Analysis of Variance (PERMANOVA), in: Wiley StatsRef: Statistics Reference Online. John Wiley & Sons, Ltd, pp. 1–15. https://doi.org/10.1002/9781118445112.stat07841

Bholowalia, P., 2014. EBK-Means: A Clustering Technique based on Elbow Method and K-Means in WSN. International Journal of Computer Applications 105.

Bormpoudakis, D., Sueur, J., Pantis, J.D., 2013. Spatial heterogeneity of ambient sound at the habitat type level: ecological implications and applications. Landscape Ecol 28, 495–506. https://doi.org/10.1007/s10980-013-9849-1

Bradfer‐Lawrence, T., Gardner, N., Bunnefeld, L., Bunnefeld, N., Willis, S.G., Dent, D.H., 2019. Guidelines for the use of acoustic indices in environmental research. Methods Ecol Evol 10, 1796–1807. https://doi.org/10.1111/2041-210X.13254

Cortes, C., Vapnik, V., 1995. Support-vector networks. Machine Learning 20, 273–297. https://doi.org/10.1007/BF00994018

Darras, K., Furnas, B., Fitriawan, I., Mulyani, Y., Tscharntke, T., 2018. Estimating bird detection distances in sound recordings for standardizing detection ranges and distance sampling. Methods in Ecology and Evolution 9, 1928–1938. https://doi.org/10.1111/2041-210X.13031

Dormann, C.F., Elith, J., Bacher, S., Buchmann, C., Carl, G., Carré, G., Marquéz, J.R.G., Gruber, B., Lafourcade, B., Leitão, P.J., Münkemüller, T., McClean, C., Osborne, P.E., Reineking, B., Schröder, B., Skidmore, A.K., Zurell, D., Lautenbach, S., 2013. Collinearity: a review of methods to deal with it and a simulation study evaluating their performance. Ecography 36, 27–46. https://doi.org/10.1111/j.1600-0587.2012.07348.x

Hartigan, J.A., Wong, M.A., 1979. Algorithm AS 136: A K-Means Clustering Algorithm. Applied Statistics 28, 100. https://doi.org/10.2307/2346830

Kruskal, J.B., 1964. Multidimensional scaling by optimizing goodness of fit to a nonmetric hypothesis. Psychometrika 29, 1–27. https://doi.org/10.1007/BF02289565

Likas, A., Vlassis, N., J. Verbeek, J., 2003. The global k-means clustering algorithm. Pattern Recognition 36, 451–461. https://doi.org/10.1016/S0031-3203(02)00060-2

Pieretti, N., Duarte, M.H.L., Sousa-Lima, R.S., Rodrigues, M., Young, R.J., Farina, A., 2015. Determining Temporal Sampling Schemes for Passive Acoustic Studies in Different Tropical Ecosystems. Tropical Conservation Science 8, 215–234. https://doi.org/10.1177/194008291500800117

Rigotti, J.A., Pompêo, C.A., Fonseca, A.L. d’Oliveira, 2019. Effects of urbanization on habitat characteristics: what are the responses of habitat alteration on functional feeding groups of aquatic invertebrates? Biotemas 32, 29–44. https://doi.org/10.5007/2175-7925.2019v32n4p29

Rousseeuw, P.J., 1987. Silhouettes: a graphical aid to the interpretation and validation of cluster analysis. Journal of computational and applied mathematics 20, 53–65.

Wu, J., Chen, X.-Y., Zhang, H., Xiong, L.-D., Lei, H., Deng, S.-H., 2019. Hyperparameter Optimization for Machine Learning Models Based on Bayesian Optimization 17.

Yambem, S.D., Chorol, S., Jain, M., 2021. More than just babble: functional and structural complexity of vocalizations of Jungle Babbler. Behav Ecol Sociobiol 75, 118. https://doi.org/10.1007/s00265-021-03018-z

Yang, S., Berdine, G., 2017. The receiver operating characteristic (ROC) curve. The Southwest Respiratory and Critical Care Chronicles 5, 34–36.
